# Glomerular Retention and Corticomedullary Distribution of Circulating Polystyrene Particles in Perfused Human Kidneys

**DOI:** 10.64898/2026.12.22.776172

**Authors:** Yan Cui, Zheying Sun, Qinghao Zhang, Benjamin D. Cowley, Kar-Ming Fung, Qinggong Tang, Tingting Gu

## Abstract

Microplastics are increasingly detected in human tissues, yet their intrarenal distribution remains poorly understood. Here, we investigated the distribution of fluorescent polystyrene microplastic particles of two sizes (0.5 µm and 3 µm) in an *ex vivo* human kidney perfusion model. Following perfusion, cryosectioned tissues were analyzed by fluorescence microscopy to quantify regional and glomerular particle burden. Both particle sizes were enriched in glomeruli, although the degree of glomerular enrichment and broader intrarenal distribution varied with particle size and kidney condition. In two stable, viable kidneys, 0.5 µm particles showed marked glomerular and cortical enrichment: 88% and 90% of the 0.5 µm particle area was located within glomeruli, although glomeruli occupied only 12.7% and 10.2% of the corresponding analyzed cortical area. The corresponding cortex-to-medulla burden ratios were 30.9 and 46.1. The 3 µm particles were also enriched within glomeruli. After normalization for the approximately 217-fold greater number of 0.5 µm particles administered under equal-mass dosing, estimated dose-normalized glomerular burden was 4.12- and 5.91-fold greater for 0.5 µm than for 3 µm particles in the two stable viable kidneys, respectively. One transitional kidney that lost viability during perfusion showed a mixed distribution pattern, with markedly reduced cortical confinement despite persistent strong glomerular enrichment. In two severely compromised kidneys, glomerular enrichment of 0.5 µm particles was reduced with cortical confinement markedly diminished. The fraction of 0.5 µm particle area within glomeruli decreased to 32% and 37%, while cortex-to-medulla burden ratios fell to 0.75 and 0.11, respectively, indicating a shift toward greater medullary and extraglomerular accumulation. Prominent vascular-associated and periglomerular deposition were also observed in compromised kidneys. Together, these findings identify the human glomerulus as an important retention site for circulating plastic particles and demonstrate that the magnitude and regional pattern of renal particle retention vary with kidney functional status. Stable viable kidneys exhibited strong glomerular and cortical enrichment, whereas compromised kidneys showed weaker cortical confinement and broader intrarenal distribution. These results provide direct evidence of viability-associated differences in particle biodistribution in perfused human kidneys and establish a foundation for mechanistic studies of particle-glomerular and particle-microvascular interactions.

**TRANSLATIONAL STATEMENT:** Microplastics are found in human tissues, but where circulating particles settle inside the kidney is unknown. We circulated fluorescent polystyrene particles of two sizes through five human kidneys declined for transplantation and maintained outside the body on a perfusion machine. In stable, viable kidneys, both particle sizes accumulated in glomeruli, the kidney’s filtering units, far more than their small share of tissue area would predict, and the cortex held many times more particles than the medulla. In severely compromised kidneys, this confinement was weaker and particles spread more widely. These findings from five kidneys suggest that glomeruli capture circulating particles and that kidney condition influences where particles are retained.

## INTRODUCTION

Microplastics are increasingly detected in human blood^1–6^ and tissues,^7–11^ indicating widespread systemic exposure. Despite growing concern regarding their biological effects, the fate of circulating microplastics within human organs remains poorly understood. Microplastics have been identified in human lung tissue, although their route of entry could not be determined.^10^ Experimental evidence for vascular retention comes from rats, in which intravenously administered polystyrene microparticles were trapped in pulmonary capillaries in a size-dependent manner.^12^ In the human kidney, little is known about how particle size influences intrarenal localization or whether particle retention varies with kidney viability during perfusion.^8,13,14^

The kidney is uniquely positioned to interact with circulating particulate matter. Receiving approximately one-fifth of cardiac output and containing a highly specialized glomerular microvascular network, the kidney continuously filters large volumes of blood.^15–17^ The glomerular capillary bed therefore represents a major interface between circulating particles and the renal filtration apparatus and may therefore play an important role in determining their intrarenal fate. Although previous studies demonstrated size-dependent appearance of plastic particles in blood and urine, direct information regarding their renal localization remains limited. For example, 100 nm polystyrene (PS) particles were detected in both blood and urine following systemic exposure in mice, whereas 3 µm particles exhibited distinct clearance characteristics.^18^ Whether the glomerulus acts as a barrier, conduit, or retention site for circulating microplastics has not been established.^19^ Consequently, it remains unclear whether microplastics accumulate within glomerular structures, traverse into downstream compartments, or distribute more broadly throughout the kidney. Understanding whether the glomerulus serves as a retention compartment for circulating microplastics is fundamental to defining the renal fate of these particles.

Alterations in renal architecture may further influence particle handling. Structural injury affecting glomeruli, tubules, and microvascular networks could disrupt normal compartmentalization mechanisms and lead to abnormal particle retention and redistribution.^17,20^ Chronic kidney disease (CKD) is characterized by progressive structural damage and declining rental function may alter the retention and clearance of circulating microplastics.^13^ Recent reviews have highlighted CKD as a potential high-risk condition for microplastic accumulation because impaired renal function may reduce particle elimination while increasing susceptibility to environmental toxicants.^13,21–23^ However, direct evidence regarding how compromised kidneys handle circulating particles remains scarce.

We hypothesized that smaller particles would show greater glomerular retention relative to the administered particle number, and that the relationship between particle size and glomerular retention would vary with kidney viability during perfusion. We also hypothesized that regional particle distributions would differ between kidneys with compromised viability and those that remained stable during perfusion.

Here, we used *ex vivo* perfused human kidneys to investigate the glomerular and renal distribution of fluorescent microplastic PS particles of two sizes, 0.5 µm and 3 µm. We quantified glomerular enrichment and corticomedullary distribution across kidneys with differing functional status and used dose normalization to compare glomerular retention between particle sizes. Our findings demonstrate that both particle sizes are retained within human glomeruli, with greater estimated dose-normalized glomerular burden of 0.5 µm particles, and that compromised kidney viability is associated with weaker cortical confinement and broader intrarenal redistribution of circulating particles.

## METHODS

### Human kidney samples

Human kidneys declined for transplantation were obtained through an organ procurement protocol approved by the Institutional Review Board (IRB no. 12462) and Organ Procurement Organization. Five kidneys were included in the study and underwent cryosectioning and fluorescence microscopy for microplastic biodistribution analyses. Donor characteristics, including age, sex, cause of death, kidney donor profile index (KDPI), cold ischemia time, and procurement variables, are summarized in Table 1.

**Table 1.** Donor characteristics, kidney pathology, and perfusion parameters of human kidneys included in the study.

|  | **Stable viable** |  | **Transitional** | **Compromised** |  |
| **Variable** | **V1** | **V2** | **T** | **C1** | **C2** |
|---|---|---|---|---|---|
| ***Donor characteristics*** |  |  |  |  |  |
| Age, years | 73 | 75 | 69 | 71 | 65 |
| Sex | Male | Male | Female | Male | Male |
| KDPI, % | 84 | 90 | 86 | 96 | 97 |
| DBD or DCD | DCD | DCD | DCD | DCD | DCD |
| Peak creatinine, mg/dL | 2.47 | 0.87 | 1.53 | 3.8 | 1.15 |
| Terminal creatinine, mg/dL | 1.63 | 0.78 | 0.65 | 1.7 | 1.07 |
| Dialysis | No | No | No | No | No |
| Cold ischemia time | 27 h 1 min | 17 h 11 min | 30 h 30 min | 44 h 48 min | 41 h 23 min |
| Warm ischemia time, min | 0 | 39 | 19 | 0 | 28 |
| ***Kidney pathology*** |  |  |  |  |  |
| Global glomerulosclerosis, % | 42 | 47 | / | / | 27 |
| IFTA, % | 26 to 50 | 26 to 50 | 5 to 25 | / | 5 to 25 |
| Arteriolar hyalinosis | Moderate to severe | Moderate to severe | None | Moderate to severe | Moderate to severe |
| Acute tubular injury | No | No | No | No | Yes |
| ***Perfusion parameters*** |  |  |  |  |  |
| Total NMP duration, h | 3 | 3 | 3 | 3 | 3 |
| Mean renal blood flow, mL/min | 130 | 200 | 200 | 200 | 200 |
| Mean arterial pressure (mmHg) | 87 | 85 | 76 | 94 | 86 |
| Estimated pressure/flow ratio (mmHg·min/mL) | 0.669 | 0.425 | 0.380 | 0.470 | 0.430 |
| Arteriovenous oxygen saturation difference, ΔSO<sub>2</sub> % | 8 | 11 | 3 | 2 | 2 |

DBD, donation after brain death. DCD, donation after circulatory death. KDPI, kidney donor profile index. IFTA, interstitial fibrosis and tubular atrophy. ΔSO<sub>2</sub>, arteriovenous difference in oxygen saturation. /, not available. Moderate to severe arteriolar hyalinosis involved more than 1 arteriole.

For descriptive analyses of particle biodistribution, the five kidneys subjected to fluorescence microscopy were categorized according to perfusion condition as stable viable (V1 and V2), transitional (T), or compromised (C1 and C2). These categories reflected functional status during normothermic machine perfusion (NMP), rather than baseline histopathology or transplant suitability. V1 and V2 had cold ischemia time ≤30 h and remained physiologically stable during normothermic machine perfusion (NMP). The transitional kidney had a cold ischemia time between 30 and 36 hours and lost viability after the first half hour of perfusion. C1 and C2 had cold ischemia time >36 hours. The arteriovenous oxygen saturation difference, given as ΔSO₂, used as a supportive indicator of metabolic activity, was 8% and 11% in V1 and V2, 3% in the transitional kidney, and 2% in both compromised kidneys. The imaging datasets analyzed for each kidney are summarized in Table 2.

**Table 2.** Imaging data analyzed for each kidney.

|  | **0.5 µm** |  |  | **3.0 µm cortex** |  |  |  | **3.0 µm medulla** |  |  |
| **Kidney** | **Fields** | **Glomeruli** | **Area, mm<sup>2</sup>** | **Fields** | **Area, mm<sup>2</sup>** | **Particles** | **Glomerular area, %** | **Fields** | **Area, mm<sup>2</sup>** | **Particles** |
|---|---|---|---|---|---|---|---|---|---|---|
| ***Stable viable*** |  |  |  |  |  |  |  |  |  |  |
| V1 | 9 | 22 | 4.6 | 9 | 4.6 | 67 | 12.7 | 18 | 8.5 | 3 |
| V2 | 25 | 34 | 10.6 | 14 | 8.4 | 115 | 10.2 | 8 | 4.5 | 2 |
| ***Transitional*** |  |  |  |  |  |  |  |  |  |  |
| T | 10 | 19 | 6.0 | 32 | 18.9 | 34 | 9.4 | 10 | 6.0 | 1 |
| ***Compromised*** |  |  |  |  |  |  |  |  |  |  |
| C1 | 19 | 29 | 11.4 | 19 | 11.4 | 96 | 11.1 | 7 | 3.8 | 18 |
| C2 | 19 | 21 | 11.0 | 20 | 11.6 | 10 | 5.4 | 19 | 11.4 | 26 |

### Human kidney procurement and *ex vivo* normothermic machine perfusion

At the donor hospital, kidneys were recovered using standard organ procurement procedures designed to minimize warm ischemia time.^24–26^ Following procurement, the kidneys were flushed via the renal artery with cold (4°C) University of Wisconsin (UW) preservation solution until the venous effluent was visually clear. Kidneys were subsequently maintained in static cold storage in UW solution using standard triple-bag transport procedures at approximately 4°C.

Upon arrival at the laboratory, kidneys were prepared under cold ischemic conditions. The renal artery and vein were dissected free of excess perivascular tissue, and the renal artery was cannulated with a 12-Fr arterial cannula positioned proximal to the first arterial bifurcation and secured with double 3-0 silk ties. Cannulation integrity was confirmed by flushing with 50 mL of cold heparinized preservation solution.

Normothermic Machine Perfusion (NMP) was performed using a customized circuit driven by a Medtronic Performer cardiopulmonary bypass system equipped with a membrane oxygenator and heat exchanger. A representative photograph of the *ex vivo* kidney NMP platform, including the perfusion circuit, physiologic monitoring systems, and intravascular particle-administration setup, is shown in Supplementary Figure S1. The circuit was primed with Gelofusine, human albumin, and leukocyte-depleted packed red blood cells to achieve a target hematocrit of approximately 25%. The total perfusate volume was approximately 1 L and contained nutritional, anticoagulant, antimicrobial, electrolyte, and metabolic supplements. Prior to perfusion, perfusate pH was adjusted to 7.35-7.40 using sodium bicarbonate.

Perfusion was conducted at 37°C using a sweep gas consisting of 95% O₂ and 5% CO₂. Kidneys were initially reperfused at a mean arterial pressure (MAP) of 30-40 mmHg, which was gradually increased to a target MAP of 75-85 mmHg over the first 20-60 minutes of NMP. The 30-minute physiological stabilization period began at the start of NMP and therefore overlapped with this MAP ramp. Perfusion was maintained under pressure-controlled conditions throughout the experiment. In kidneys exhibiting elevated vascular resistance, operationally defined as renal blood flow <50 mL/min at the target MAP, intra-arterial verapamil was administered in 2.5-mg boluses as needed, to a maximum cumulative dose of 10 mg.

Perfusate samples were collected every 30 minutes and analyzed using an i-STAT 1 analyzer (Abbott Point of Care Inc., Princeton, NJ, USA). Perfusate pH, ionized calcium, and glucose concentrations were maintained within predefined physiologic ranges using protocolized supplementation. Hemodynamic, metabolic, and renal functional parameters were monitored throughout the perfusion and particle-exposure periods.

Following physiological stabilization, fluorescent microplastic particles were introduced into the arterial limb of the perfusion circuit, as described below. After the 20-minute particle infusion and 10-minute saline flush, NMP was continued for 2 hours before tissue collection, for a total NMP duration of 3 hours.

### Microplastic particles and administration

Fluorescent polystyrene (PS) microspheres were used as model microplastic particles. Two particle sizes were studied: internally dye-loaded Fluoresbrite® Red PS microspheres (0.5 µm diameter; Polysciences Inc., Warrington, PA, USA; Cat. No. 19507) and Fluoresbrite® Yellow-Green PS microspheres (3.0 µm diameter; Polysciences Inc., Cat. No. 17155). Particles were supplied as sterile 2.5% (w/v) aqueous suspensions without sodium azide and were used as received.

PS was selected because it is among the common polymer types reported in human blood and multiple human tissues, including kidney, urinary tract, liver, and lung, and is widely used as a model polymer in experimental biodistribution and toxicology studies.^1,8,9,14,27–31^ Internally dye-loaded microspheres were selected to provide stable fluorescence while minimizing modification of the external particle surface. Surface-conjugated fluorophores were avoided because surface functionalization could alter particle physicochemical properties and biological interactions.

The 0.5 µm and 3.0 µm PS microsphere sizes were selected to examine size-dependent vascular transport and renal localization.^32,33^ Previous experimental studies have demonstrated differences in biodistribution and renal clearance between submicron and micrometer-scale PS particles.^18,34^ The 0.5 µm particle provided a submicron population capable of accessing glomerular and microvascular compartments and potentially undergoing cellular endocytic uptake while remaining detectable by fluorescence microscopy. In contrast, the 3.0 µm PS microspheres represented a larger microscale population expected to experience greater physical restriction within the renal vasculature and, where cellular uptake occurs, to favor phagocytic or other larger-particle uptake mechanisms. Together, these sizes enabled assessment of how particle dimensions influence renal distribution and microanatomic localization.

Immediately prior to administration, 1 mL of each particle stock suspension (2.5% w/v) was combined and diluted with sterile saline to a final injection volume of 20 mL, containing 25 mg of each particle size. Following 30 minutes of physiological stabilization under NMP, the mixed microplastic suspension was infused through the arterial sampling port at 1 mL/min over 20 minutes. An additional 10 mL of sterile saline was subsequently infused at the same rate (1 mL/min) over 10 minutes through the same line to flush residual particles from the tubing and injection system. Based on an approximately 1-L perfusate volume, the nominal perfusate concentration was 25 µg/mL for each particle size. Based on manufacturer specifications, this corresponded to approximately 3.64 × 10⁸ 0.5-µm particles/mL and 1.68 × 10⁶ 3.0-µm particles/mL, yielding an approximately 217-fold difference in administered particle number. Equal-mass dosing was selected to administer the same polymer mass for both particle sizes. For cross-size comparisons, estimated glomerular particle-equivalent burden was subsequently normalized to the nominal administered particle number for each size.

Following the initial 30-minute stabilization period, particles were infused over 20 minutes and flushed with saline over 10 minutes, and NMP was then continued for 2 hours, resulting in a total NMP duration of 3 hours before tissue collection.

The nominal perfusate concentration of 25 µg/mL per particle size was selected to facilitate fluorescence-based visualization and quantification of acute particle biodistribution within the limited duration of *ex vivo* NMP. The exposure was not intended to reproduce circulating concentrations associated with chronic environmental exposure.

### Tissue collection and cryosectioning

At the completion of perfusion, tissue samples were collected from predefined cortical and medullary regions of each kidney without prior vascular washout. Samples were embedded in optimal cutting temperature (OCT) compound, rapidly frozen, and stored at -80°C until sectioning. Cryosections were prepared at 8 µm thickness and mounted on glass slides and imaged without additional staining to preserve intrinsic particle fluorescence.

### Confocal fluorescence microscopy

Fluorescence imaging was performed using a Leica SP8 confocal laser scanning microscope (Leica Microsystems, Wetzlar, Germany). Fluoresbrite® Yellow-Green (3.0 µm) microspheres were excited using an Argon laser, and emitted fluorescence was collected over 500-550 nm. Fluoresbrite® Red (0.5 µm) microspheres were excited at 561 nm using a Diode-Pumped Solid State (DPSS) laser, with emission collected over 571-650 nm. Corresponding transmitted-light images were acquired to identify renal anatomical structures. For figure presentation, fluorescence from 0.5-µm and 3.0-µm particles was pseudocolored magenta and cyan, respectively.

Cortical and medullary regions were imaged using a 10x objective (0.30 NA), with adjacent fields were stitched to generate larger tissue maps. Images used for quantitative analysis had a lateral pixel size of 0.7575 × 0.7575 µm. Quantitative measurements were performed on single optical sections rather than z-stack projections. Confocal z-stacks were acquired at a z-step of 0.5 µm. Additional high-resolution z-stacks were acquired using 20x (0.75 NA, oil) and 63x (1.40 NA, oil) objectives to examine individual PS microspheres and particle localization.

Glomeruli were identified morphologically in corresponding transmitted-light images based on renal corpuscle and capillary-tuft architecture. Quantitative analyses included all eligible fields collected according to the sampling strategy, and representative fields were selected for figure presentation. Bowman’s space was visually assessed across confocal z-series for the presence of particle-associated fluorescence.

### Quantification of microplastic distribution

Microplastic biodistribution was evaluated using two principal metrics: (i) glomerular enrichment and retention and (ii) corticomedullary distribution. Vascular-associated and periglomerular localization patterns were additionally assessed qualitatively in representative fluorescence images.

#### Glomerular enrichment

Glomeruli were manually segmented on corresponding transmitted-light images to define glomerular regions of interest (ROI_G_). For each glomerulus, a 0-50 µm periglomerular reference annulus was generated by expanding the glomerular boundary outward by 50 µm and subtracting the original glomerular ROI. Regions containing adjacent glomeruli, large vessels, tissue folds, tears, or non-tissue background regions were excluded. Where annuli from adjacent glomeruli overlapped, shared pixels were assigned to the nearest glomerulus.

Glomerular enrichment ratio (GER) was calculated as the ratio of particle burden density within the glomerulus (D_in_) to that in the corresponding extraglomerular reference region (D_out_).

The two particle sizes required different quantification approaches because of their markedly different abundance and imaging characteristics. For 0.5-µm particles, dense and frequently overlapping fluorescence prevented reliable particle-by-particle counting. The red fluorescent channel was therefore segmented using the MaxEntropy threshold in ImageJ/Fiji (National Institutes of Health, Bethesda, MD, USA), and burden density was expressed as particle-positive area fraction. GER_50_ was calculated using the 0-50 µm periglomerular annulus as the reference region. If no particle-positive signal was detected in the annulus (D_out_ = 0), GER_50_ was considered undefined and the glomerulus was ranked above all finite GER_50_ values. The proportion of total particle-positive area located within glomeruli was also calculated.

For 3.0-µm particles, individual particles were readily resolved and quantified as particle counts normalized to tissue area. Because the 0-50 µm periglomerular annulus rarely contained a 3.0-µm particle, D_out_ was defined as particle density in the extraglomerular cortical tissue of the same imaging field rather than the periglomerular annulus. Accordingly, enrichment values for the two particle sizes were analyzed separately, and raw enrichment ratios were not directly compared between sizes.

#### Dose-normalized comparison of glomerular particle burden

Because individual 0.5-µm particles could not be reliably resolved, fluorescence-positive area within each glomerular ROI was converted to an estimated particle-equivalent number by dividing the total particle-positive area (A_0.5_) by the theoretical projected area of a single 0.5-µm particle:

For cross-size comparisons, counts were pooled across matched glomerular profiles. Area-weighted burden was calculated as the summed count divided by the summed glomerular area and multiplied by 10,000. Dose-normalized relative burden was calculated by dividing the pooled 0.5-µm/3.0-µm count ratio by the approximately 217-fold difference in administered particle number. Values represent estimated particle equivalents for 0.5-µm particles and direct counts for 3.0-µm particles. All 22 glomerular profiles in V1 and 34 in V2 were included, including profiles with no detected 3.0-µm particles.

#### Regional cortex and medulla distribution

For regional distribution analyses, cortical and medullary regions were identified morphologically and analyzed separately. Fluorescence microspheres were quantified within each compartment using automated ImageJ thresholding and particle-counting analysis, and particle densities were normalized to tissue area to allow comparison across specimens. Vascular-associated and periglomerular localization patterns were reviewed on representative fluorescence images and were not quantified. Cortex-to-medulla ratio (CMR) was calculated as the ratio of cortical particle density to medullary particle density.

For 0.5 µm particles, density was the particle-positive area fraction. For 3.0 µm particles, CMR was also recalculated from stitched cortical scans alone.

### Statistical analysis

Data are presented as ratios with exact 95% confidence intervals, or as medians with interquartile ranges, unless otherwise specified. Because this study primarily aimed to characterize spatial localization patterns, analyses were considered exploratory. The kidney was the unit of biological replication. Fields and glomeruli were technical replicates nested within each kidney. They were not treated as independent samples in comparisons between kidneys or between viability classes. Glomerular localization was tested within each kidney. For 3.0 µm particles, we used an exact conditional Poisson test of the density ratio between glomeruli and the rest of the cortex. The rate ratio and its exact 95% confidence interval are reported. For 0.5 µm particles, the particle-positive area fraction of each glomerulus was compared with that of its own ring by a paired Wilcoxon signed rank test. Ratios from the five kidneys were pooled with a DerSimonian and Laird random effects model on the log scale. Cortical and medullary densities were compared by an exact conditional Poisson test with tissue area as exposure. Many 3.0 µm fields contained no particles. We therefore repeated the analysis in three ways. We redistributed particles at random within each field while keeping the observed count of that field. We resampled fields with replacement. We removed all fields without particles. The association of each measure with viability class across the five kidneys was tested by Spearman correlation. With five kidneys in three ordered classes there are only 30 distinct rank orders, so exact permutation *P* values were used. The smallest two-sided *P* value that this design can give is 0.067. Groups of two kidneys were described and were not tested. Tests were two sided. No adjustment was made for multiple comparisons. Analyses were done in Python 3.11 with SciPy 1.17.1 and statsmodels 0.14.6. A *P* value <0.05 was considered statistically significant.

## RESULTS

### Study overview

Five human kidneys declined for transplantation were included in this study (Figure 1). Following a 30-minute stabilization period under NMP, fluorescent 0.5 µm and 3.0 µm PS microplastics were infused through the arterial perfusion circuit over 20 minutes and flushed with saline for 10 minutes, after which perfusion continued for 2 hours (total NMP duration, 3 hours) prior to analysis. Tissue from all five kidneys was collected, cryosectioning, and examined by fluorescence microscopy to assess particle localization.

**Figure 1.**
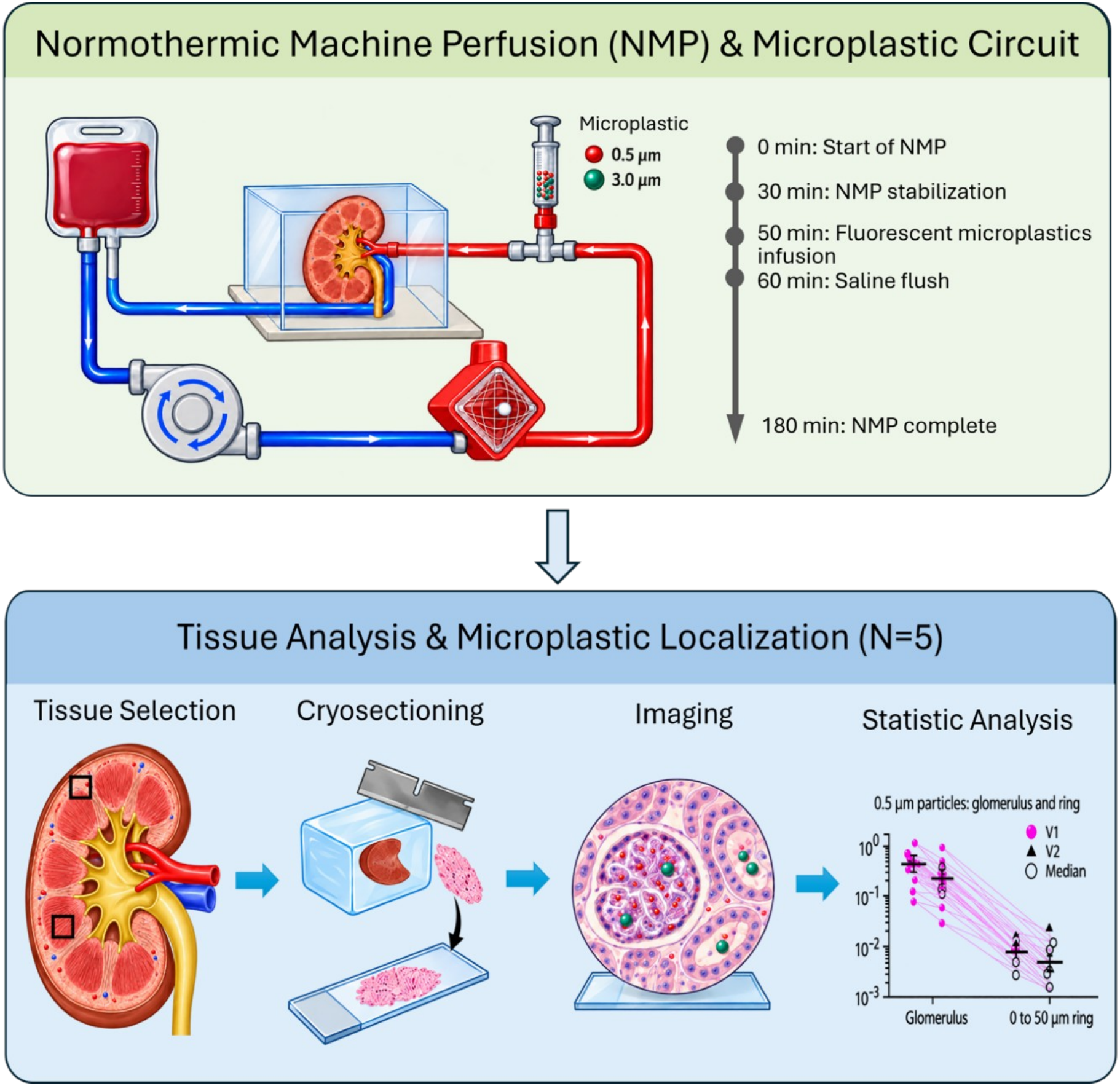
Experimental workflow for microplastic perfusion and spatial distribution analysis in human donor kidneys. (A) Study design and experimental workflow. Five human kidneys declined for transplantation were obtained through LifeShare and subjected to *ex vivo* NMP. Following an initial 30-minute stabilization period, a mixed suspension containing fluorescent PS microplastics (0.5 µm red microspheres and 3.0 µm green microspheres) was administered through the arterial perfusion circuit. After a 20-minute particle infusion and a 10-minute saline flush, NMP was continued for 2 hours, for a total NMP duration of 3 hours, before tissue collection and downstream analyses. All five kidneys underwent tissue collection, cryosectioning, fluorescence microscopy, and quantitative image analysis. (B) Schematic of the NMP circuit showing the RBC-based perfusate reservoir, roller pump, oxygenator, arterial inflow, venous outflow, and arterial microplastic injection port. Fluorescent microspheres were introduced through the arterial line during active perfusion. (C) Tissue processing and image-analysis workflow. Cortical and medullary tissue samples were collected following perfusion, embedded in OCT compound, cryosectioned, and imaged by brightfield and fluorescence microscopy. Glomeruli were identified morphologically in corresponding brightfield images. Fluorescent microspheres were quantified by automated ImageJ/Fiji thresholding and particle-counting analysis. Red (0.5 µm) and green (3.0 µm) microspheres were analyzed separately, and particle densities were compared between glomerular regions of interest (ROIs) and adjacent non-glomerular parenchymal regions.

Based on functional status during NMP, two kidneys remained physiological stable (stable viable, V1 and V2), one lost viability after the initial 30-minute stabilization period (transitional, T), and two exhibited compromised function during perfusion (compromised, C1 and C2). Donor and perfusion characteristics are summarized in Table 1, and imaging datasets are summarized in Table 2. This workflow enabled assessment of size-dependent microplastic localization within intact human kidneys.

### Both particle sizes are retained within glomeruli in viable human kidneys

Fluorescence microscopy demonstrated prominent glomerular localization of circulating microplastics in both viable kidneys. The 0.5-µm particles formed dense fluorescent clusters within glomerular tufts, whereas adjacent extraglomerular cortical regions generally exhibited substantially lower signal (Figure 2A-C). High-magnification imaging further demonstrated both clustered and discrete 0.5-µm particle signals within glomerular structures (Supplementary Figure S2).

**Figure 2.**
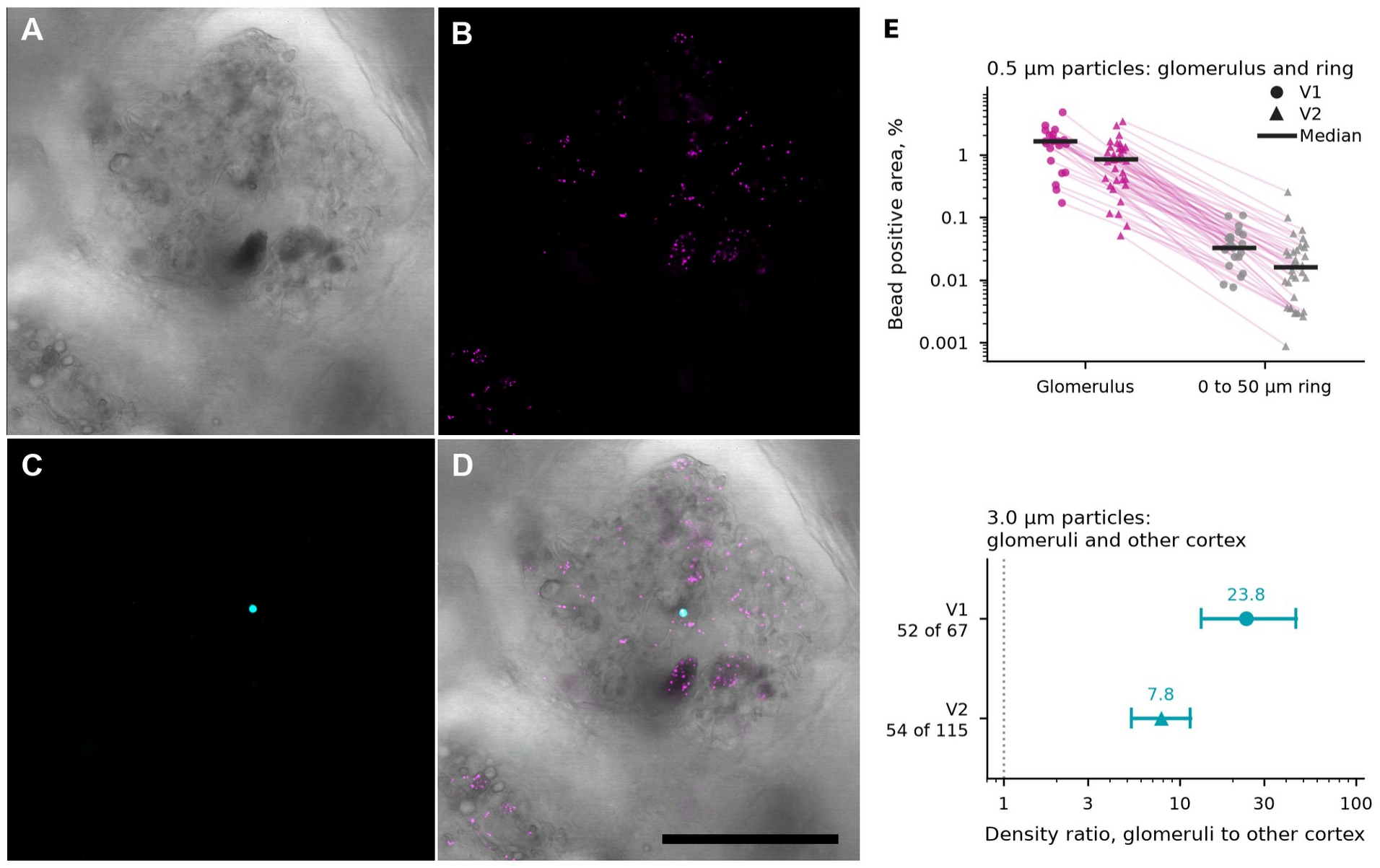
Glomerular enrichment of 0.5-µm and 3.0-µm microplastics in viable human kidneys. (A) Brightfield image of a representative glomerulus. (B) Fluorescence image showing 0.5 µm red PS microspheres. (C) Fluorescence image showing 3.0 µm green PS microspheres. (D) Overlay of panels A to C. The 0.5 µm particles are distributed through the glomerular tuft. One 3.0 µm particle lies in the same glomerulus. (E) Quantification of glomerular localization in the viable kidneys V1 and V2. Upper: particle-positive area fraction of 0.5 µm particles in each glomerulus and in its 0 to 50 µm ring, 56 glomeruli. Lines join paired values and bars mark kidney medians. Lower: density ratio of 3.0 µm particles between glomeruli and the rest of the cortex with exact 95% confidence intervals, from 23 cortical fields and 182 particles. Both comparisons had *P* < 0.001 in each kidney. Scale bar, 100 µm (shown in D; applies to A-D).

Stitched cortical imaging further illustrated distinct spatial patterns for the two particle sizes. The 0.5-µm fluorescence frequently formed dense clusters corresponding to glomerular profiles, whereas individual 3.0-µm particles were more broadly distributed throughout the cortex, including both glomerular and extraglomerular regions (Supplementary Figure S3). Confocal z-series imaging further demonstrated intraglomerular localization of both particle sizes, with clustered 0.5-µm fluorescence and discrete 3.0-µm particles observed within glomerular tufts. Across more than 30 glomeruli examined, no detectable particle-associated fluorescence from either particle size was observed within Bowman’s space (Supplementary Figure S4).

#### Quantitative analysis confirmed strong glomerular enrichment of 0.5-µm particles

In V1 and V2, 88% and 90%, respectively, of the total particle-positive area was located within glomeruli, although glomeruli occupied only 12.7% and 10.2% of the analyzed cortical tissue area. Median GERs were 38.2 in V1 and 38.9 in V2, and GER exceeded 1 in all 56 glomeruli. Within each kidney, the particle-positive area fraction was greater within glomeruli than in the corresponding periglomerular reference regions (paired Wilcoxon signed-rank test, *P* < 0.001 for both kidneys; Figure 2E shows the paired values for every glomerulus).

The 3.0 µm PS microspheres were also found enriched within glomeruli, although they were substantially less abundant because equal-mass dosing delivered approximately 217-fold fewer 3.0 µm than 0.5 µm particles. In V1, 52 of 67 cortical particles (78%) lay inside glomeruli, which occupied 12.7% of the analyzed cortical area. In V2, 54 of 115 particles (47%) were located within glomeruli, which occupied 10.2% of the area. Glomerular particle density was 23.8-fold greater than the extraglomerular cortex density in V1 (95% CI 13.2 to 45.5) and 7.8-fold greater in V2 (95% CI 5.3 to 11.4; *P* < 0.001 for both kidneys, Table 3). These findings remained robust in sensitivity analyses involving within-field particle redistribution, field resampling, and exclusion of particle-negative fields.

**Table 3.**
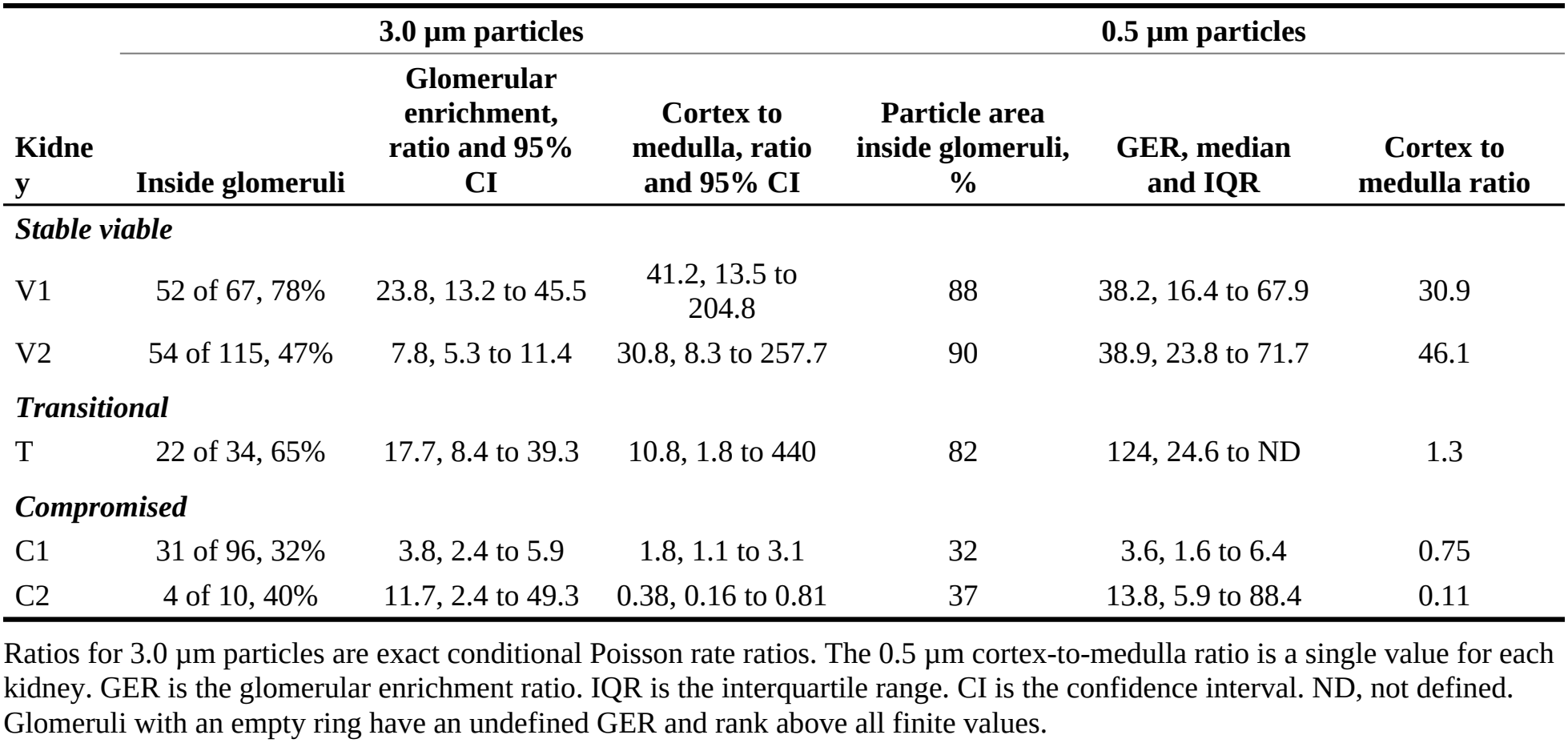
Glomerular and cortical localization of 0.5 µm and 3.0 µm particles in each kidney.

|  | **3.0 µm particles** |  |  | **0.5 µm particles** |  |  |
| **Kidney** | **Inside glomeruli** | **Glomerular enrichment, ratio and 95% CI** | **Cortex to medulla, ratio and 95% CI** | **Particle area inside glomeruli, %** | **GER, median and IQR** | **Cortex to medulla ratio** |
|---|---|---|---|---|---|---|
| ***Stable viable*** |  |  |  |  |  |  |
| V1 | 52 of 67, 78% | 23.8, 13.2 to 45.5 | 41.2, 13.5 to 204.8 | 88 | 38.2, 16.4 to 67.9 | 30.9 |
| V2 | 54 of 115, 47% | 7.8, 5.3 to 11.4 | 30.8, 8.3 to 257.7 | 90 | 38.9, 23.8 to 71.7 | 46.1 |
| ***Transitional*** |  |  |  |  |  |  |
| T | 22 of 34, 65% | 17.7, 8.4 to 39.3 | 10.8, 1.8 to 440 | 82 | 124, 24.6 to ND | 1.3 |
| ***Compromised*** |  |  |  |  |  |  |
| C1 | 31 of 96, 32% | 3.8, 2.4 to 5.9 | 1.8, 1.1 to 3.1 | 32 | 3.6, 1.6 to 6.4 | 0.75 |
| C2 | 4 of 10, 40% | 11.7, 2.4 to 49.3 | 0.38, 0.16 to 0.81 | 37 | 13.8, 5.9 to 88.4 | 0.11 |

Ratios for 3.0 µm particles are exact conditional Poisson rate ratios. The 0.5 µm cortex-to-medulla ratio is a single value for each kidney. GER is the glomerular enrichment ratio. IQR is the interquartile range. CI is the confidence interval. ND, not defined. Glomeruli with an empty ring have an undefined GER and rank above all finite values.

Because equal-mass dosing resulted in different administered particle numbers, we additionally performed a dose-normalized analysis. Fluorescence-positive area for 0.5-µm particles was converted to estimated particle equivalents, and counts for both sizes were normalized to the summed area of matched glomerular profiles. After accounting for the approximately 217-fold greater number of 0.5-µm particles administered, their estimated dose-normalized glomerular burden was 4.12 times that of 3.0-µm particles in V1 and 5.91 times in V2 (Table 4).

**Table 4.** Glomerular burden and dose-normalized relative burden of 0.5- and 3.0-µm PS particles in stable viable kidneys.

| **Kidney** | **Matched glomerular profiles** | **0.5-µm burden\*** | **3-µm burden\*** | **Raw burden ratio** | **Dose-normalized relative burden†** |
|---|---|---|---|---|---|
| V1 | 22 | 798.1 | 0.892 | 894.7× | 4.12× |
| V2 | 34 | 511.4 | 0.399 | 1282.8× | 5.91× |

\* Area-weighted particles per 10 000 µm<sup>2</sup> glomerular area, calculated as the summed particle count divided by the summed area of matched glomerular profiles. Values represent estimated particle equivalents for 0.5-µm particles and direct counts for 3-µm.
† Dose-normalized relative burden was calculated by dividing the pooled 0.5-µm/3-µm count ratio by the approximately 217-fold difference in administered particle number, with the 3-µm value set to 1.

Together, these findings demonstrate preferential glomerular localization of both particle sizes in the two stable viable kidneys, with an approximately four- to sixfold greater estimated dose-normalized glomerular particle-equivalent burden for the 0.5-µm particle population.

### Both particle sizes show strong cortical enrichment in viable human kidneys

To determine whether regional microplastic distribution differed between major renal compartments, particle burden was quantified separately in cortical and medullary regions (Figure 3A). Both 0.5 µm and 3.0 µm particles were preferentially localized to the cortex in the two viable kidneys, with comparatively little signal in the medulla (Figure 3A-D).

**Figure 3.**
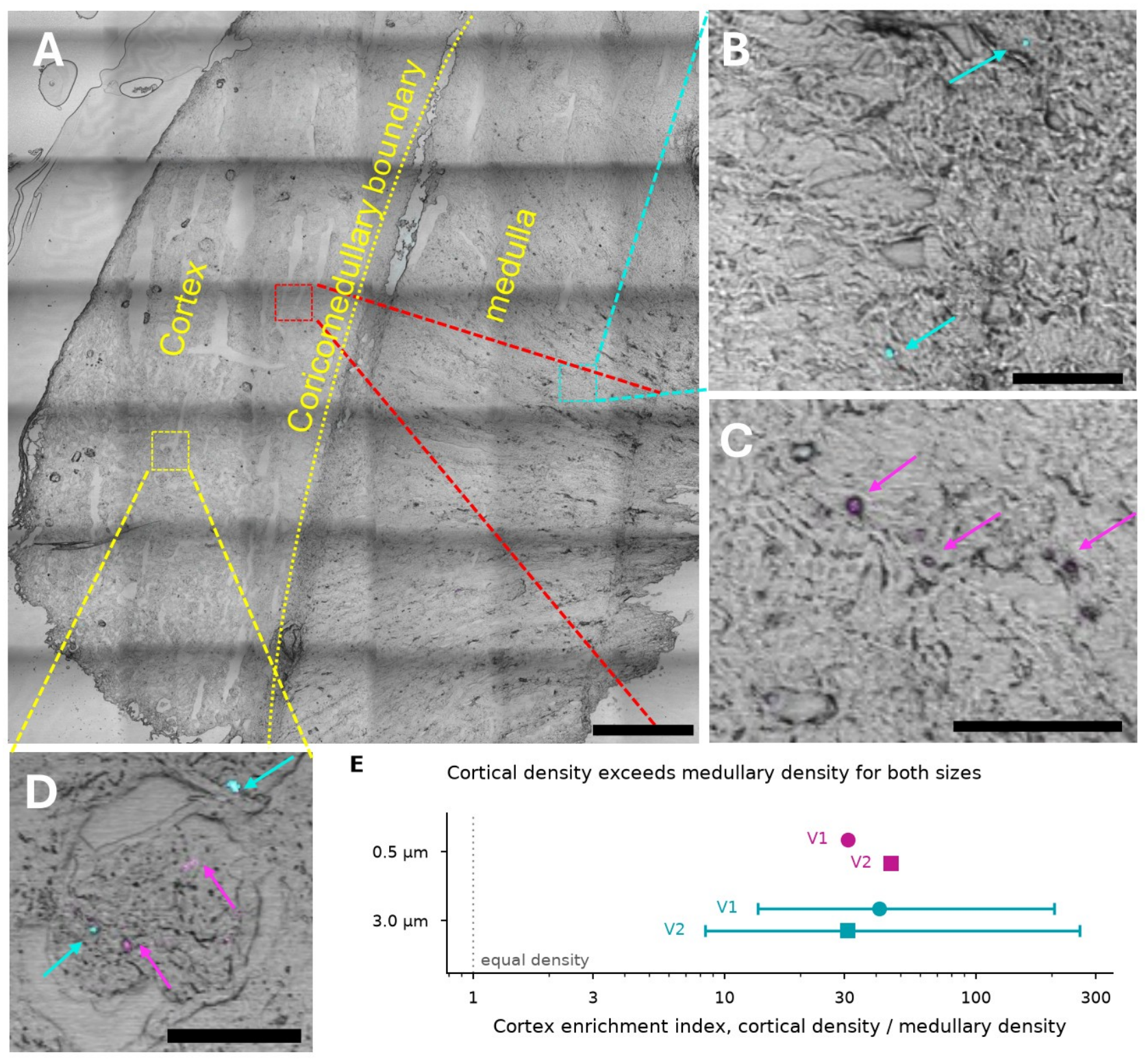
Cortical enrichment of microplastics in viable human kidneys. (A) Low-magnification overview image of a viable human kidney section demonstrating the spatial distribution of fluorescent microplastics across cortical and medullary regions. The yellow dashed line indicates the corticomedullary boundary separating the cortex from the medulla. Representative regions used for higher-magnification imaging are indicated by dashed boxes. (B) Representative medullary region showing sparse microplastic accumulation. Cyan arrows indicate representative 3.0 µm particles. (C) Representative cortical region demonstrating increased microplastic accumulation relative to the medulla. Magenta arrows indicate representative 0.5 µm particles. (D) Higher-magnification image of a cortical glomerulus demonstrating localized accumulation of 0.5 µm particles within glomerular structures. (E) Quantification of cortex-to-medulla ratio. Density was the particle count per mm² for 3.0 µm particles and the particle-positive area fraction for 0.5 µm particles. Values are shown for the stable viable kidneys V1 and V2. Whiskers show exact 95% confidence intervals and are available only for 3.0 µm particles. Scale bars: (A-D) 100 µm.

For 0.5 µm particles, CMRs were 30.9 in V1 and 46.1 in V2. The corresponding ratios for 3.0 µm particles were 41.2 in V1 (95% CI 13.5 to 204.8) and 30.8 in V2 (95% CI 8.3 to 257.7). Thus, strong cortical enrichment was observed for both particle sizes. Because the confidence intervals for the 3.0 µm estimates overlapped the 0.5 µm values and the two particle populations were quantified using different measurement approaches, these data do not establish a difference in the magnitude of corticomedullary enrichment between particle sizes.

### Compromised kidneys show weaker glomerular confinement and altered spatial intrarenal particle distribution

The localization pattern observed in viable kidneys was markedly altered in the two severely compromised kidneys. Representative stitched images showed broad, diffuse 0.5 µm particle distribution in C1 and C2 compared with the discrete cortical and glomerular clusters observed in V1 and V2 kidneys (Figure 4A-D). Compromised kidneys also exhibited greater medullary accumulation and more frequent periglomerular and vascular-associated particle localization (Supplementary Figure S5).

**Figure 4.**
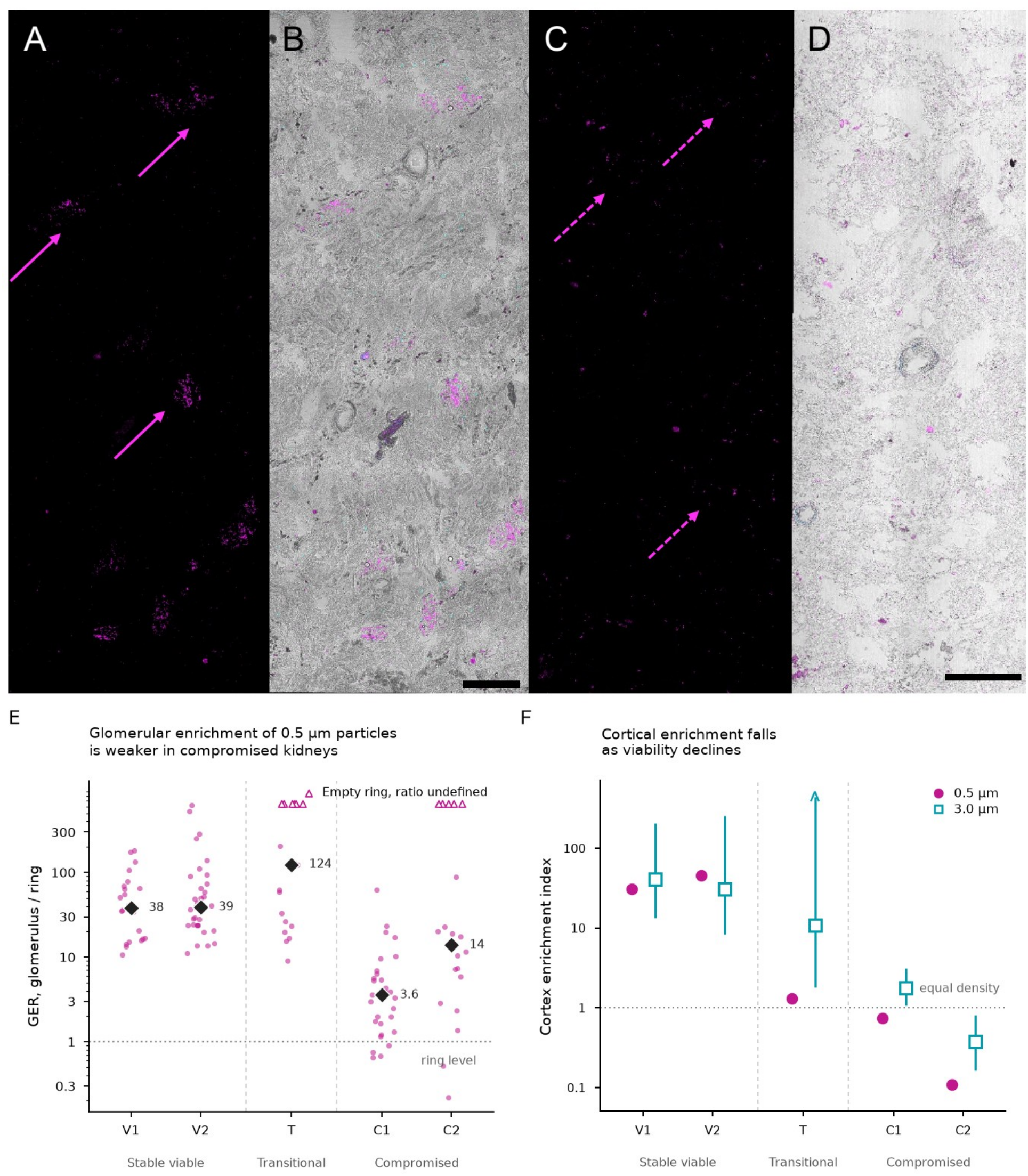
Compromised human kidneys exhibit weaker cortical confinement and altered intrarenal particle distribution. (A) Representative stitched fluorescence image showing the distribution of 0.5 µm microplastics in a viable human kidney. Submicron particles exhibit a distinct clustered localization pattern (solid arrows). (B) Corresponding merged brightfield-fluorescence image demonstrating focal accumulation of 0.5 µm particles within discrete cortical regions. (C) Representative stitched fluorescence image from a compromised, non-viable kidney. The clustered localization pattern observed in viable kidneys is largely absent, and particles exhibit a more diffuse spatial distribution (dashed arrows). (D) Corresponding merged brightfield-fluorescence image demonstrating broader tissue distribution and reduced regional confinement of 0.5 µm particles in compromised kidney tissue. (E) Quantification of glomerular enrichment of 0.5 µm particles. Each point is one glomerulus on a log scale, and diamonds mark the kidney median. GER is the particle-positive area fraction in the glomerulus divided by that in its 0 to 50 µm ring. Kidneys are grouped as stable viable, transitional, and compromised. The dotted line marks a ratio of 1. Triangles at the top mark glomeruli whose ring held no signal. Their GER is undefined and they rank above all finite values in the medians. (F) Quantification of cortical enrichment. Each symbol is one kidney. The CMR is the cortical density divided by the medullary density, on a log scale. Filled symbols are 0.5 µm particles. Open symbols are 3.0 µm particles with exact 95% confidence intervals. The dotted line marks equal density in cortex and medulla. Groups of two kidneys are described and were not tested. Scale bars: (A-D) 100 µm.

The change in corticomedullary distribution was pronounced for both particle sizes. For 0.5 µm particles, CMR decreased from 30.9 and 46.1 in the viable kidneys to 0.75 in C1 and 0.11 in C2. A similar shift was observed for the 3.0 µm particles, with CMR decreasing to 1.8 in C1 (95% CI 1.1 to 3.1), and to 0.38 in C2 (95% CI 0.16 to 0.81). Medullary density of 3.0 µm particles increased to 4.7 and 2.3 particles/mm² in C1 and C2, respectively, compared with 0.35 and 0.44 particles/mm² in V1 and V2. Reanalysis using stitched cortical scans yielded the same overall pattern, indicating that the result was not explained by glomerulus-targeted cortical sampling.

Figure 4F shows the CMR of every kidney. Recalculating the 3.0 µm index from stitched cortical scans alone gave 21.7 for V1, 43.2 for V2, 1.6 for C1, and 0.45 for C2. The pattern therefore does not depend on glomerulus-targeted sampling.

GER decreased from 38.2 and 38.9 in V1 and V2 to 3.6 in C1 and 13.8 in C2. Figure 4E shows GER for every glomerulus. The share of particle-positive area inside glomeruli fell from 88% and 90% in V1 and V2 to 32% in C1 and 37% in C2. The ratio fell because the signal inside glomeruli decreased more than the signal in the surrounding ring. The median particle-positive area fraction inside glomeruli was 0.16% in C1 and 0.09% in C2, against 1.63% in V1 and 0.85% in V2. GER stayed above 1 in 86% of glomeruli in C1 and 90% in C2. The periglomerular annuli of five glomeruli in C2 contained no detectable particle-positive signal, and these were counted as above 1. The particle-positive area fraction remained higher in the glomerulus than in its ring in both kidneys, paired Wilcoxon test, *P* < 0.001 in each. Glomerular enrichment was therefore reduced and not lost. This was also true for 3.0 µm particles. Their enrichment remained significant in C1, 3.8 times, 95% CI 2.4 to 5.9, and in C2, 11.7 times, 95% CI 2.4 to 49.3. Across all five kidneys the pooled enrichment of 3.0 µm particles was 10.3 times, 95% CI 5.3 to 20.0, with substantial heterogeneity, I² 85%. Table 3 gives the values for each kidney.

### The transitional kidney shows dissociation between glomerular retention and cortical confinement

The transitional kidney showed a mixed distribution pattern rather than a uniformly intermediate phenotype. Glomerular retention of 0.5 µm particles remained pronounced, with a median GER of 124 and 82% of particle-positive area inside glomeruli. The periglomerular annuli of 6 glomeruli out of the total 19 glomeruli in the transitional kidney held no detectable particle-positive signal. In contrast, the cortex confinement was substantially reduced, with a 0.5 µm CMR of 1.3, approaching equal cortical and medullary burden. For 3.0 µm particles, the CMR was 10.8, although the estimate was imprecise (95% CI, 1.8 to 440). These findings suggest that glomerular enrichment and corticomedullary confinement may represent partially distinct aspects of renal particle handling. Because the transitional category contained only one kidney, these observations are descriptive and do not establish a temporal sequence.

Across the five kidneys ordered by viability class, CMR decreased for both particle sizes, and the proportion of 0.5 µm particle-positive area located within glomeruli also declined (Spearman rho was −0.95 for each). The exact permutation *P* value was 0.067, which is the smallest attainable two-sided value given five kidneys distributed across three ordered categories. Accordingly, these findings are interpreted as a strong descriptive trend rather than statistically significant evidence of an association. Median GER of 0.5 µm particles and the glomerular enrichment of 3.0 µm particles did not follow the same monotonic relationship with viability status (Spearman ρ = −0.63 and −0.47, respectively).

## DISCUSSION

### Principal findings

This study provides direct visualization and quantitative analysis of circulating microplastic localization in perfused human kidneys. Three principal findings emerged. First, both 0.5 µm and 3.0 µm PS particles were enriched within human glomeruli, establishing the glomerular compartment as an important site of retention for circulating microplastics. Second, after accounting for the approximately 217-fold difference in administered particle number, 0.5 µm particles exhibited approximately four- to sixfold greater dose-normalized glomerular retention than 3.0 µm particles in both stable viable kidneys. Third, kidneys with compromised viability displayed markedly weaker cortical confinement and broader intrarenal particle distribution, accompanied by increased medullary particle burden for both particle sizes and more prominent extraglomerular and vascular-associated localization. The transitional kidney further suggested that glomerular enrichment and corticomedullary confinement may not change in parallel.

### Glomerular retention of circulating microplastics

Recent studies have established that nano- and microplastic particles can reach the kidney, including detection in human kidney tissue and urine,^8^ while experimental studies have reported renal structure and functional effects following particle exposure.^34,35^ However, the intrarenal sites at which circulating particles are retained remain incompletely defined. Sun et al. showed that fluorescent 100-nm and 3-µm PS particles could enter the circulation and appear in urine after systemic, pulmonary, or oral exposure in mice, indicating that particles spanning the nano- to micrometer scale can reach the renal filtration pathway.^18^ However, that study quantified particles in blood and urine and did not identify the renal compartments responsible for their retention or transit.

Other animal studies have demonstrated renal accumulation and size-dependent biological effects of plastic particles. Meng et al. reported that 50-nm, 300-nm, 600-nm, and 4-µm PS particles reached and accumulated in mouse kidneys after oral exposure, with particle size and aggregation state influencing tissue distribution and nephrotoxicity.^34^ Xiong et al. similarly found that chronic exposure to 80-nm, 0.5-µm, and 5-µm PS particles produced size-dependent renal injury, including inflammatory responses, oxidative stress, apoptosis, and fibrosis; histological studies also identified changes involving the glomerular compartment.^35^ These studies establish the kidney as a target organ for plastic particles but provide limited information on the preferential localization of circulating particles within human renal microanatomy.

A recent study by Triebel et al. provides particularly relevant mechanistic context. Using orally administered spherical and irregular microplastic particles in mice, together with intravital multiphoton microscopy and isolated perfused mouse kidneys, the authors detected irregular particles within renal blood vessels, glomeruli, and tubules.^19^ Irregular particles were associated with phagocytic cells and produced capillary flow disturbances, vascular and tubular lesions, increased glomerular albumin filtration, and enhanced proximal tubular albumin uptake, consistent with disruption of the glomerular filtration barrier. Importantly, these effects depended strongly on particle morphology, with irregular particles producing substantially greater renal injury than spherical particles.^19^

Previous renal-targeting studies also demonstrate that micrometer-scale particles can undergo glomerular retention. Prikhozhdenko et al. reported that 3-µm polymeric microcapsules administered through the renal artery accumulated within cortical glomeruli in mice, with the extent and persistence of retention dependent on administered dose.^36^

Our findings extend prior animal studies by demonstrating preferential glomerular localization of both submicron and micrometer-scale PS particles in perfused human kidneys. The higher estimated dose-normalized burden of 0.5-µm particles further suggests a size-dependent component of glomerular particle retention. To our knowledge, this study provides the first direct evidence of preferential glomerular localization of circulating submicron microplastics in perfused human kidneys.

The present observations are also consistent with previous work using *ex vivo* human kidney perfusion to study synthetic nanoparticle delivery. Tietjen et al. demonstrated that polymeric nanoparticles administered during normothermic perfusion can accumulate within the renal vascular endothelium and can also nonspecifically concentrate in obstructed or poorly perfused vascular regions.^37^ Although those particles were designed nanocarriers rather than environmental microplastics, the findings support the broader concept that local vascular architecture, endothelial interactions, and regional perfusion can strongly influence the renal distribution of circulating particulate matter.

Several mechanisms may contribute to the glomerular enrichment and the apparent size-dependent difference in particle burden. The specialized glomerular capillary network exposes circulating particles to a large endothelial surface area, complex microvascular flow, the endothelial glycocalyx, and the glomerular filtration barrier.^15,17^ Previous nanoparticle studies have demonstrated that particle size, shape, and surface chemistry strongly influence renal transport, filtration, and interactions with kidney compartments.^33,38^ The greater estimated dose-normalized glomerular burden of 0.5-µm particles may therefore reflect size-dependent differences in microvascular transport, endothelial surface interactions, or cellular uptake, whereas the larger 3.0-µm particles may experience different physical constraints during capillary transit. However, the present study did not determine whether retained particles remained within capillary lumens or were associated with endothelial, mesangial, or immune cells. Furthermore, the approximately four- to sixfold difference was derived from particle-equivalent estimates rather than direct measurements of retained particle numbers. These potential mechanisms therefore remain speculative.

The recent findings of Triebel et al. further suggest that particle morphology may be an additional determinant of these interactions.^19^ Our present study used spherical PS microspheres and therefore cannot determine how irregular environmental particles would behave in the human glomerulus. Future studies incorporating irregular particles and cell-specific markers will be important for distinguishing intraluminal trapping from endothelial association, mesangial localization, phagocytic uptake, or passage across the filtration barrier.

### Weaker glomerular and cortical confinement in compromised kidneys

A second major finding is that kidneys with severe injury and non-viable status exhibited a strikingly different distribution pattern. In viable kidneys, submicron microplastics were largely confined to glomeruli and cortical regions, with minimal medullary accumulation. In contrast, compromised kidneys demonstrated weaker glomerular enrichment, increased medullary deposition, and prominent vascular-associated and periglomerular accumulation.

Quantitative analysis of medullary particle burden further supported the altered intrarenal distribution observed in compromised kidneys. Both 0.5-µm and 3.0-µm PS particles exhibited greater medullary accumulation in compromised kidneys than in viable kidneys, although the relative patterns differed between particle sizes. This finding suggests that reduced kidney viability may affect the distribution of circulating particles beyond the glomerular compartment. Potential contributing mechanisms include altered intrarenal perfusion, microvascular injury, and changes in vascular permeability, which may facilitate particle retention in medullary regions. However, the underlying mechanisms remain uncertain, and the limited number of kidneys precludes definitive conclusions regarding viability-dependent particle redistribution.

These findings suggest that kidney functional and preservation status may influence the spatial fate of circulating microplastics. Several mechanisms may contribute to the altered localization observed in compromised kidneys, including disruption of glomerular architecture, alterations in microvascular integrity, changes in intrarenal perfusion, increased vascular permeability, or loss of tissue viability. Because the compromised kidneys also had longer cold ischemia times and poorer physiological performance during perfusion, the present study cannot distinguish the effects of preservation injury, functional impairment, donor characteristics, and other organ-specific factors. Nevertheless, the data show that compromised kidneys have weaker spatial confinement than kidneys with stable perfusion physiology.

Differences in regional perfusion represent one plausible mechanism underlying the altered particle distribution observed in compromised kidneys. In an *ex vivo* normothermic perfusion study of human kidneys, Tietjen et al. showed that intravenously delivered nanoparticles accumulated not only within the renal vascular endothelium but also in obstructed or poorly perfused vascular regions, indicating that local hemodynamic conditions can substantially influence the spatial distribution of circulating particulate material.^37^ More broadly, renal pathological state can influence particle handling. Liu et al. reported approximately twofold greater glomerular accumulation of 20- and 100-nm nanoparticles in experimental glomerular disease than under control conditions, supporting the concept that alterations in renal microarchitecture can modify the localization of circulating particles.^39^ Although that study involved nanoscale drug-delivery particles and experimental glomerular disease rather than preservation-related loss of viability, it provides mechanistic precedent for kidney condition influencing particle distribution. Similar mechanisms could contribute to the greater vascular-associated, periglomerular, and medullary particle accumulation observed in the compromised kidneys in our study. However, regional perfusion was not measured concurrently in the kidneys used for fluorescence biodistribution analysis; therefore, we cannot determine whether altered local blood flow directly contributed to the observed distribution patterns. Future studies combining regional particle mapping with spatially matched perfusion imaging will be needed to test this possibility.

### Potential relevance to impaired kidney function and chronic kidney disease

Recent reviews have proposed that impaired kidney function may alter the renal handling of microplastics and may increase susceptibility to particle-associated injury.^13,22^ However, the relationship between chronic kidney disease and microplastic biodistribution remains poorly defined. In the present study, kidneys were categorized primarily according to cold ischemia time and physiological performance during normothermic perfusion rather than a clinical diagnosis of CKD. Therefore, our findings should not be interpreted as direct evidence of altered microplastic handling in CKD. Instead, they suggest that reduced organ viability and preservation-related functional impairment may be associated with altered intrarenal particle distribution.

The biological significance of glomerular retention remains to be determined. However, accumulating evidence suggests that chronic microplastic exposure promotes oxidative stress, inflammation, ferroptosis, fibrosis, and progressive kidney injury.^27,35,40–43^ Experimental studies have shown that prolonged exposure to PS microplastics exacerbates CKD progression and induces renal fibrosis through inflammatory, oxidative, and ferroptosis-dependent mechanisms.^41^ The greater dose-normalized retention of 0.5-µm particles within glomeruli could increase local exposure of the filtration apparatus to circulating particulate material. Conversely, the broader cortical-medullary redistribution observed in compromised kidneys may increase exposure of additional nephron and vascular compartments. The present study was not designed to assess toxicity, and therefore no causal relationship between particle localization and kidney injury can be established. Nevertheless, tissue localization is a prerequisite for downstream biological responses; identification of glomerular retention provides an anatomical framework for future studies investigating oxidative stress, inflammatory signaling, endothelial dysfunction, and cellular injury in specific renal compartments.

Future studies should determine whether glomerular retention and altered intrarenal particle distribution are associated with activation of resident renal macrophages, inflammatory cytokine production, endothelial dysfunction, and early tubular injury responses. Assessment of macrophage activation markers together with IL-6, TNF-α, and monocyte chemoattractant protein-1 (MCP-1/CCL2), together with osteopontin (OPN/SPP1) and kidney injury molecule-1 (KIM-1), and neutrophil gelatinase-associated lipocalin (NGAL), may help define the cellular and molecular mechanisms linking microplastic retention to renal injury.^40,41,43–45^

Importantly, the present *ex vivo* perfusion model was designed to investigate acute biodistribution and early tissue interactions over a limited experimental period and does not reproduce the cumulative effects of chronic environmental exposure or long-term disease progression. Accordingly, the current findings should be interpreted as early distribution and retention events that may inform future mechanistic studies, but do not establish long-term pathological consequences.

## Limitations

Several limitations should be considered. First, fluorescence biodistribution analysis included only five kidneys, with two stable viable kidneys, one transitional kidney, and two severely compromised kidneys. Kidney-level comparisons are therefore descriptive, and the observed association between viability category and regional particle distribution requires confirmation in a larger cohort. In addition, viability category was closely related to cold ischemia time and cannot be separated from other donor- or procurement-related differences. All donors were aged 65-75 years, limiting generalizability to younger donors.

Second, the study used monodisperse fluorescent PS microspheres that differ from environmentally encountered microplastics in polymer composition, morphology, weathering state, surface chemistry, and size distribution. The nominal perfusate concentration was 25 µg/mL for each particle size, yielding a combined PS concentration of 50 µg/mL. For context, Leslie et al.^1^ reported a mean summed quantifiable polymer concentration of 1.6 µg/mL in human blood, with individual measurements reaching approximately 12.5 µg/mL, whereas Brits et al.^2^ reported a mean of 0.268 µg/mL across all samples and 1.07 µg/mL among samples with quantifiable polymers. Higher mass concentrations have been reported in patients undergoing carotid endarterectomy (75.2 µg/g; Cui et al.^46^), and patients with extracranial artery stenosis (174.89 ± 24.95 µg/g; Yu et al.^47^), although differences in analytical methods, polymer coverage, detectable particle sizes, reporting units, and study populations limit direct comparisons. The present dose was selected to facilitate fluorescence-based visualization and quantification of acute intrarenal biodistribution during *ex vivo* NMP. Accordingly, this single-dose, short-duration experiment should not be interpreted as reproducing typical human circulating exposure or the cumulative effects of chronic environmental exposure.

Third, equal-mass dosing resulted in substantially different administered particle numbers between the two sizes. Although we normalized the estimated glomerular particle burden to the nominal number of particles administered to facilitate cross-size comparisons, this approach does not account for differences in particle surface area, aggregation, or size-dependent transport. The two sizes also required different quantification methods: area-based estimation for densely clustered 0.5-µm particles and direct counting for 3.0-µm particles. Overlapping fluorescence signals from 0.5-µm particles necessitated area-based estimation, whereas individual 3.0-µm particles could be directly counted. Consequently, the approximately four- to sixfold dose-normalized difference represents an estimated relative glomerular particle-equivalent burden rather than a direct measurement of retention efficiency.

Fourth, sampling density differed among renal compartments and kidneys. Cortical imaging was partly enriched for glomerulus-containing fields, whereas medullary sampling was more limited in some kidneys. The very low number of cortical 3.0 µm particles in C2 also resulted in imprecise estimates. Sensitivity analyses supported the major corticomedullary findings, but larger and more systematically sampled datasets will be required for precise kidney-level estimates.

Fifth, quantitative urine-output measurements were unavailable, limiting the assessment of excretory function during normothermic perfusion. Organ viability was therefore evaluated primarily using perfusion stability and available physiological parameters.

Finally, no terminal vascular washout was performed, so tissue-associated fluorescence could include residual circulating particles. The study did not determine the cellular or ultrastructural location of retained particles, whether particles remained free within the vascular lumen or were associated with endothelial, mesangial, epithelial, or immune cells, or whether particle aggregation changed during circulation. These questions represent important priorities for subsequent mechanistic studies.

## Conclusion

Both 0.5- and 3.0-µm polystyrene particles showed glomerular enrichment in perfused human kidneys, with greater estimated dose-normalized glomerular retention of 0.5-µm particles in the two stable viable kidneys. Compromised kidneys exhibited weaker cortical confinement and broader intrarenal particle distribution, suggesting that kidney condition may influence the spatial fate of circulating particles. These findings provide an anatomical framework for future studies defining the cellular sites of retention and determining whether local particle burden is associated with renal injury.

## DATA SHARING STATEMENT

Data supporting the findings are provided in the article and supplementary materials. Additional data and information are available from the corresponding authors upon reasonable request.

## ACKNOWLEDGMENTS

This work was supported by grants from the American Liver Foundation, National Institutes of Health (P20GM135009, P20GM162339, R01DK133717, P30CA225520), National Science Foundation (2238648, 2331409), the Research Council funded by the Office of the Vice President for Research and Partnerships of the University of Oklahoma Norman Campus, the College of Arts and Sciences of the University, as well as from the Institute for Community and Society Transformation, Data Institute for Societal Challenges. The authors would like to thank Samuel Roberts Noble Microscopy laboratory for microscopy, the Stephenson Cancer Tissue Pathology Core for tissue cryosectioning.

## AUTHOR CONTRIBUTIONS

TG, YC, and QT conceptualized and designed the study. TG and YC designed the experiments and data collection procedures. YC conducted the experiments, acquired the data, and led data processing and analysis. YC performed the organ perfusion with assistance from QZ. YC, ZS, and TG performed confocal imaging and image analysis. BDC and KMF contributed to data interpretation. TG and QT secured funding. TG supervised the study, data processing, and data management. YC and TG drafted the manuscript. All authors critically reviewed and revised the manuscript and approved the final version.

## SUPPLEMENTARY INFORMATION

**Supplementary Figure S1.**
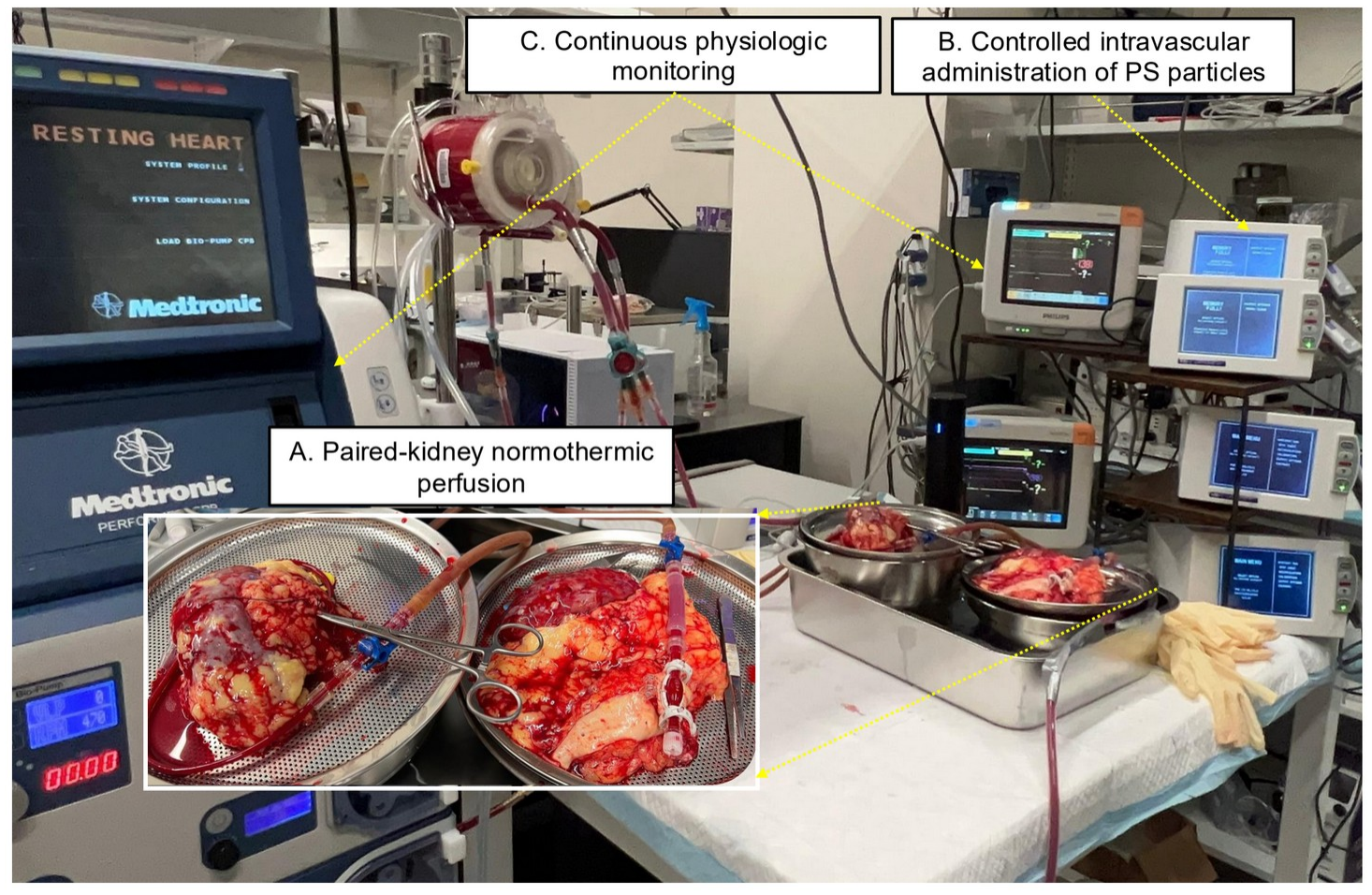
Machine perfusion. Representative photograph of the experimental setup used for human kidney normothermic machine perfusion. (A) Paired-kidney perfusion configuration showing kidneys maintained under controlled normothermic perfusion conditions. (B) Controlled intravascular administration of fluorescent PS particles through the arterial perfusion circuit. (C) Continuous monitoring of hemodynamic and physiological parameters during perfusion.

**Supplementary Figure S2.**
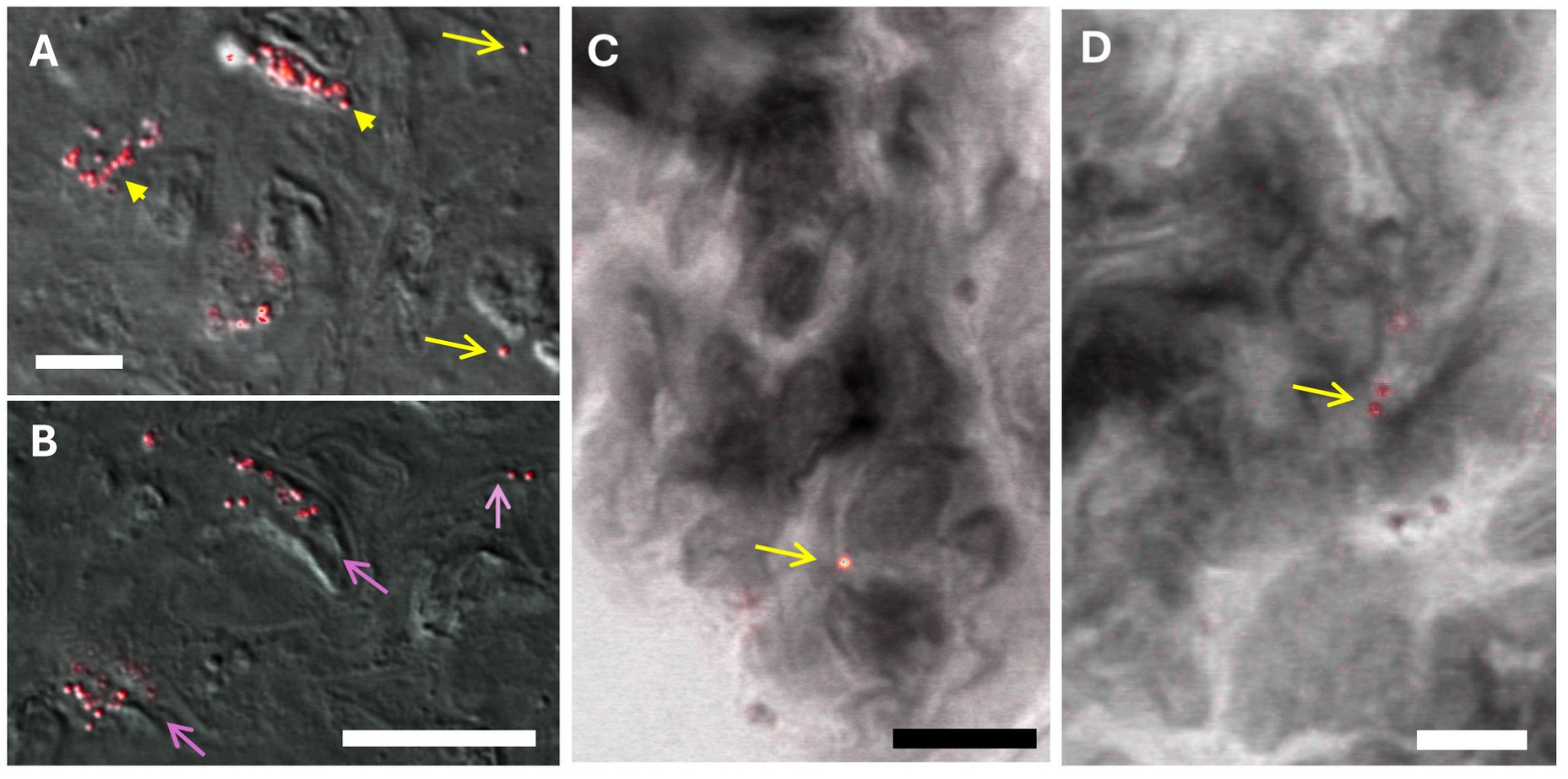
High-magnification visualization of 0.5-µm PS particles within human glomeruli. (A-D) Representative high-magnification merged transmitted-light and fluorescence images showing 0.5-µm fluorescent PS particles within glomerular structures. Particle signal was observed as both clustered fluorescence and discrete puncta within the glomerular tuft. Yellow arrowheads indicate representative particle clusters, whereas arrows indicate individual particles or small particle aggregates, and pink arrows indicate putative glomerular capillary channels identified by transmitted-light morphology. Scale bars are shown in each panel. Scale bar, 10 µm.

**Supplementary Figure S3.**
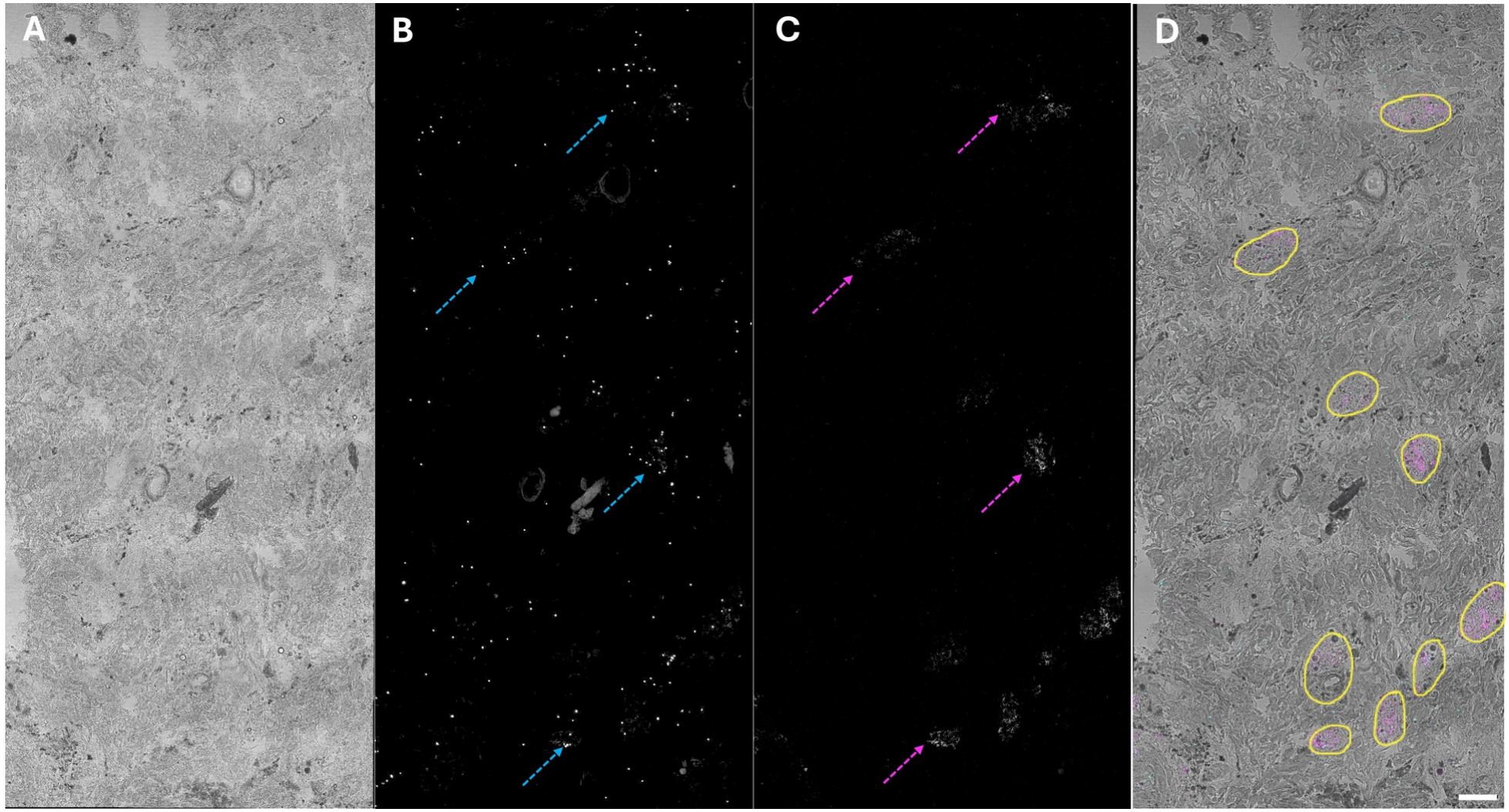
**Stitched cortical imaging illustrates distinct spatial distributions of 0.5- and 3.0-µm PS particles in a viable human kidney**. (A) Transmitted-light image of a representative cortical tissue region containing multiple glomeruli. (B) Corresponding fluorescence image showing individual 3.0-µm PS particles; cyan arrows indicate representative particles. (C) Corresponding fluorescence image showing 0.5-µm PS particle signal; magenta arrows indicate representative regions of clustered fluorescence. (D) Merged transmitted-light and fluorescence image showing the spatial relationship between particle distribution and renal microanatomy. All identifiable glomerular profiles within the field are outlined in yellow. The 0.5-µm particle signal frequently formed dense clusters within glomerular profiles, whereas 3.0-µm particles exhibited a broader cortical distribution and were observed in both glomerular and extraglomerular regions. The same tissue field is shown in all panels. Scale bar, 200 µm.

**Supplementary Figure S4.**
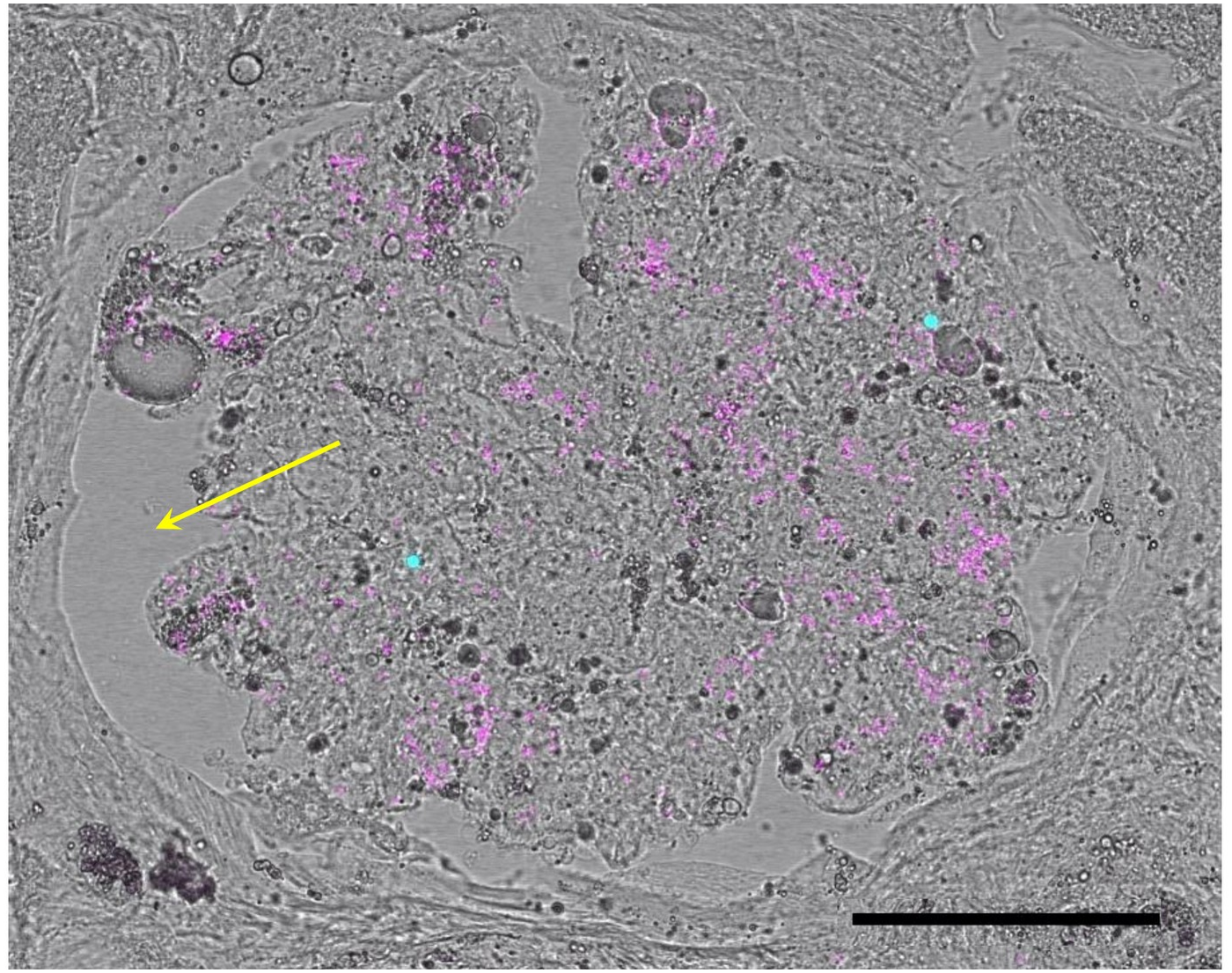
Confocal z-series imaging demonstrates intraglomerular retention of 0.5-µm and 3-µm PS particles. Representative merged transmitted-light and fluorescence image from a confocal z-series acquired through an 8-µm-thick cryosection. Particle-associated fluorescence (magenta, 0.5-µm PS particles; cyan, 3-µm PS particles) is localized within the glomerular tuft, with no detectable signal in Bowman’s space (yellow arrow). No particle-associated fluorescence was detected in Bowman’s space across more than 30 glomeruli examined by confocal z-series imaging. Scale bar, 100 µm.

**Supplementary Figure S5.**
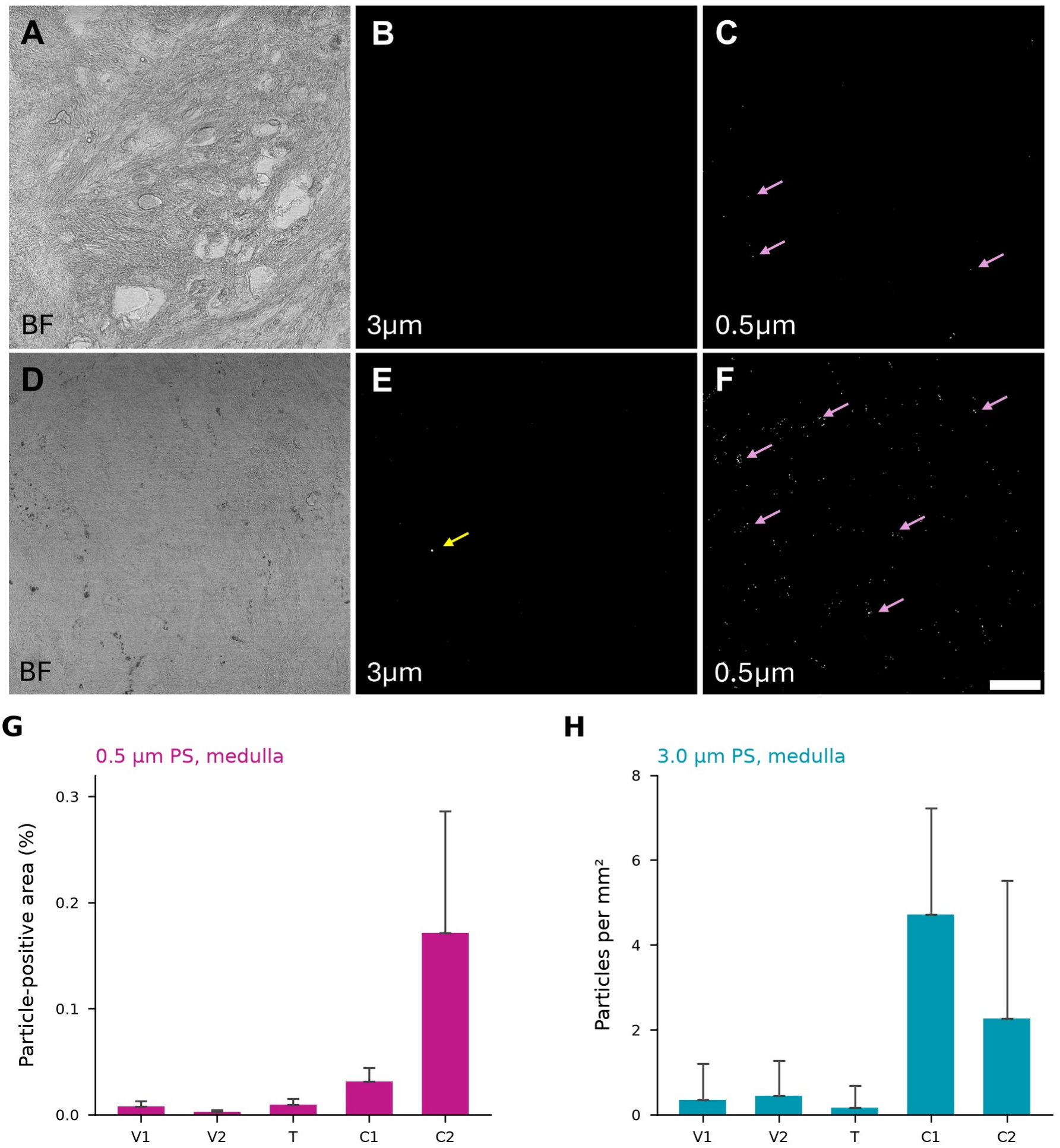
Increased medullary accumulation of polystyrene microplastics in compromised human kidneys. (A-F) Representative brightfield (BF) and fluorescence images showing the medullary distribution of fluorescent PS microplastics in stable viable (A-C) and compromised (D-F) human kidneys. Panels A and D show corresponding brightfield images; panels B and E show fluorescence from 3.0-µm PS particles, and panels C and F show fluorescence from 0.5-µm PS particles. Yellow and pink arrows indicate representative 3.0-µm particles and 0.5-µm PS particle signals, respectively. (G) Quantification of 0.5-µm PS particle-positive area fraction (%) in medullary tissue across stable viable (V1, V2), transitional (T), and compromised (C1, C2) kidneys. (H) Quantification of 3.0-µm PS particle density (particles/mm²) in medullary tissue across the same kidneys. Bars show the kidney-level value; error bars show the SD across imaging fields (upper half shown). Both particle sizes exhibited greater medullary accumulation in compromised kidneys, consistent with reduced cortical confinement. Scale bar: 100 µm.

