## Supplementary Figures S1 to S5 for "Glomerular Retention and Corticomedullary Distribution of Circulating Polystyrene Particles in Perfused Human Kidneys"

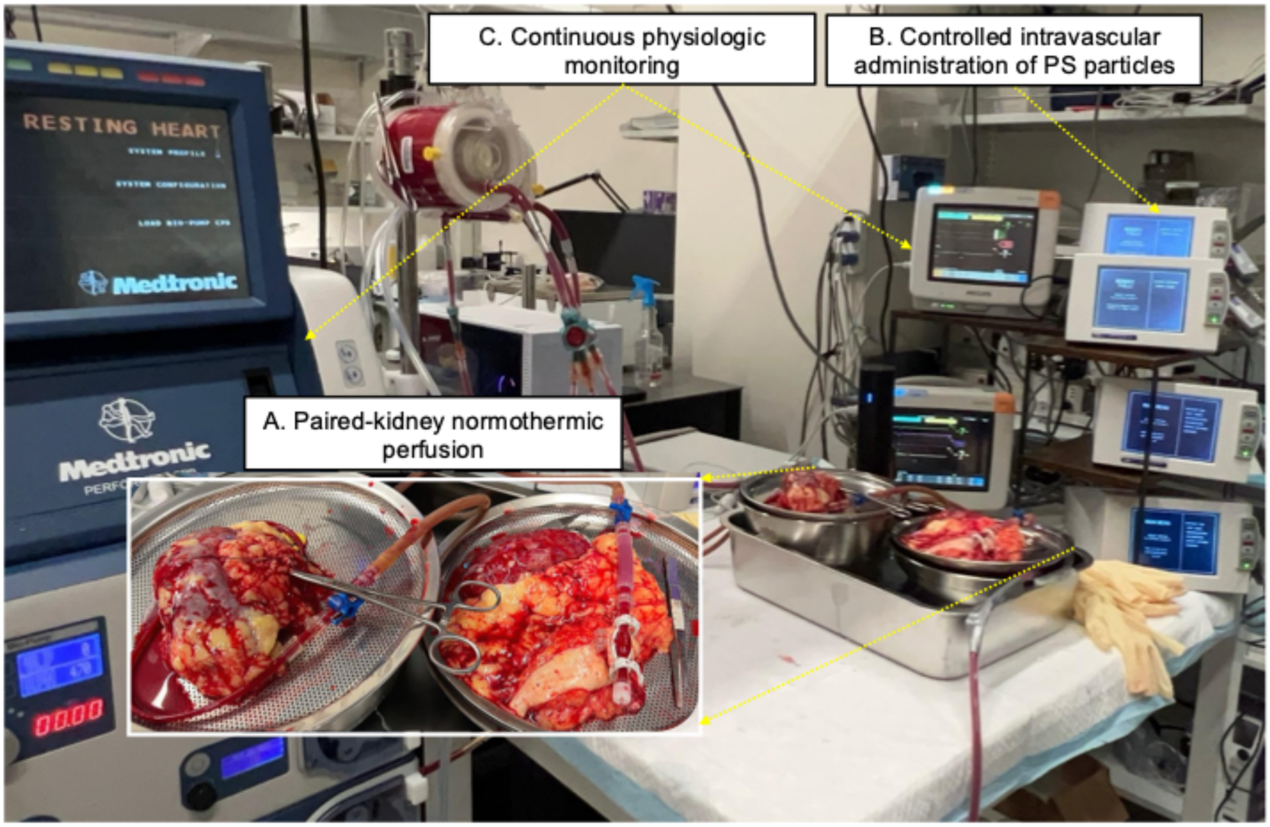


**Supplementary Figure S1. Machine perfusion.** Representative photograph of the experimental setup used for human kidney normothermic machine perfusion. (A) Paired-kidney perfusion configuration showing kidneys maintained under controlled normothermic perfusion conditions. (B) Controlled intravascular administration of fluorescent PS particles through the arterial perfusion circuit. (C) Continuous monitoring of hemodynamic and physiological parameters during perfusion.

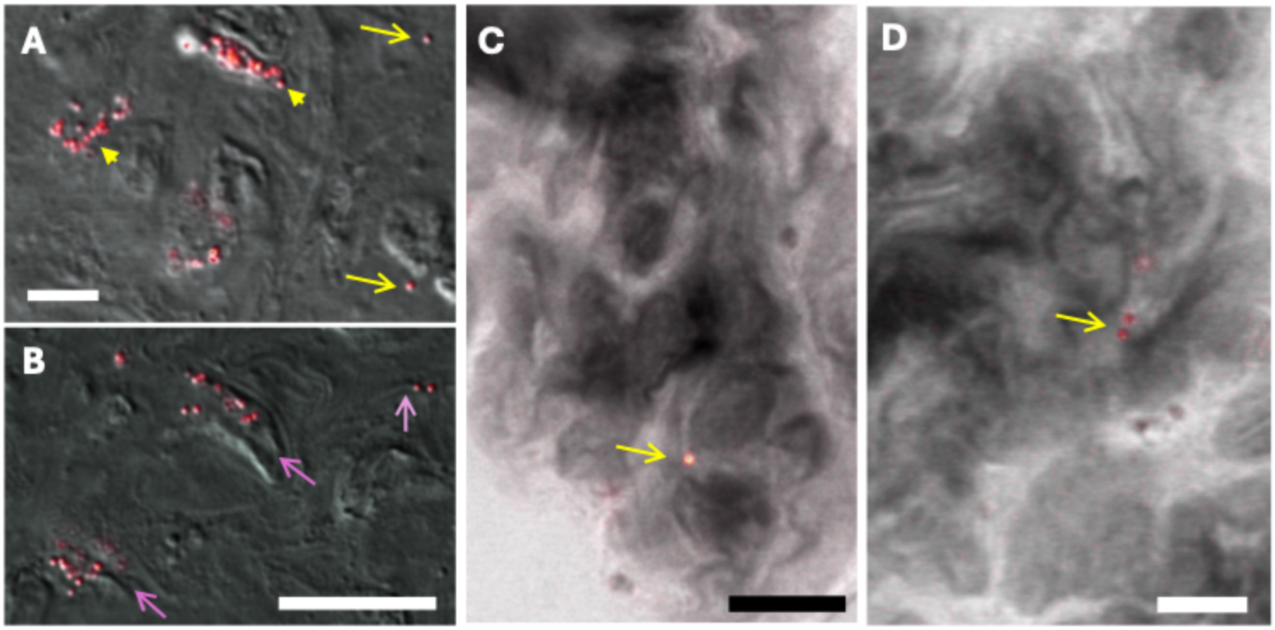


**Supplementary Figure S2. High-magnification visualization of 0.5-µm PS particles within human glomeruli.** (A-D) Representative high-magnification merged transmitted-light and fluorescence images showing 0.5-µm fluorescent PS particles within glomerular structures. Particle signal was observed as both clustered fluorescence and discrete puncta within the glomerular tuft. Yellow arrowheads indicate representative particle clusters, whereas arrows indicate individual particles or small particle aggregates, and pink arrows indicate putative glomerular capillary channels identified by transmitted-light morphology. Scale bars are shown in each panel. Scale bar, 10 µm.

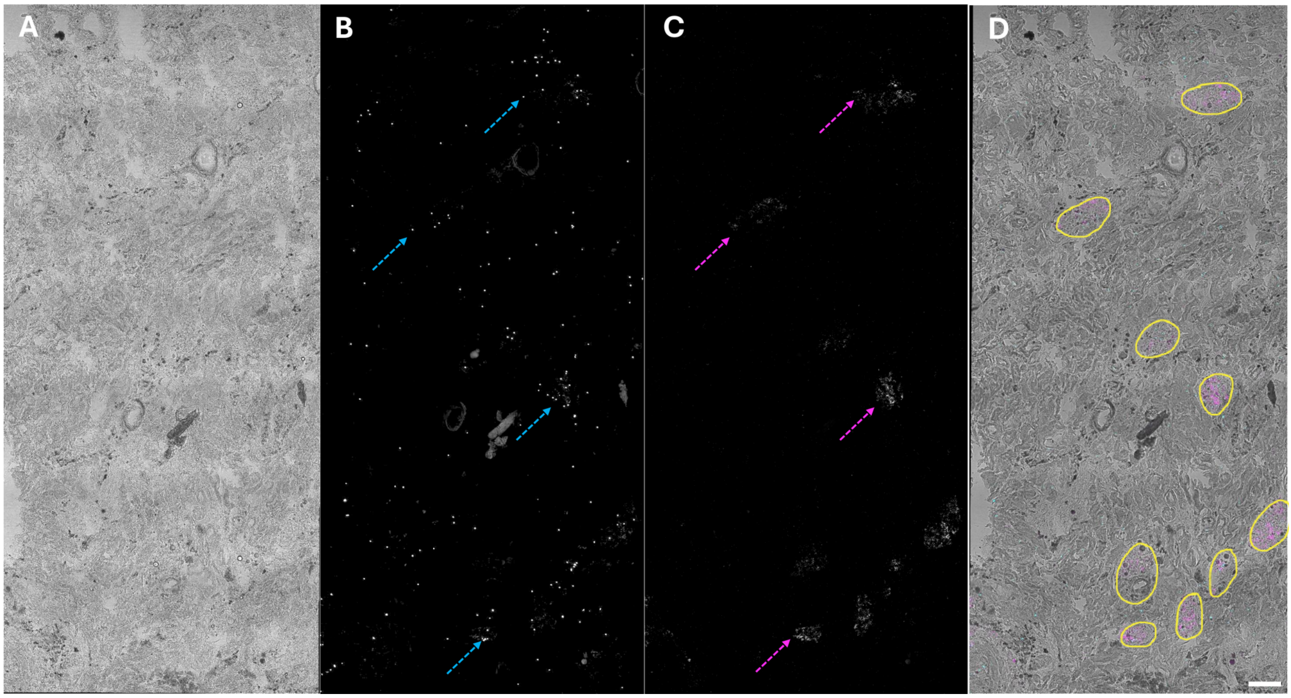


**Supplementary Figure S3. Stitched cortical imaging illustrates distinct spatial distributions of 0.5- and 3.0-µm PS particles in a viable human kidney**. (A) Transmitted-light image of a representative cortical tissue region containing multiple glomeruli. (B) Corresponding fluorescence image showing individual 3.0-µm PS particles; cyan arrows indicate representative particles. (C) Corresponding fluorescence image showing 0.5-µm PS particle signal; magenta arrows indicate representative regions of clustered fluorescence. (D) Merged transmitted-light and fluorescence image showing the spatial relationship between particle distribution and renal microanatomy. All identifiable glomerular profiles within the field are outlined in yellow. The 0.5-µm particle signal frequently formed dense clusters within glomerular profiles, whereas 3.0-µm particles exhibited a broader cortical distribution and were observed in both glomerular and extraglomerular regions. The same tissue field is shown in all panels. Scale bar, 200 µm.

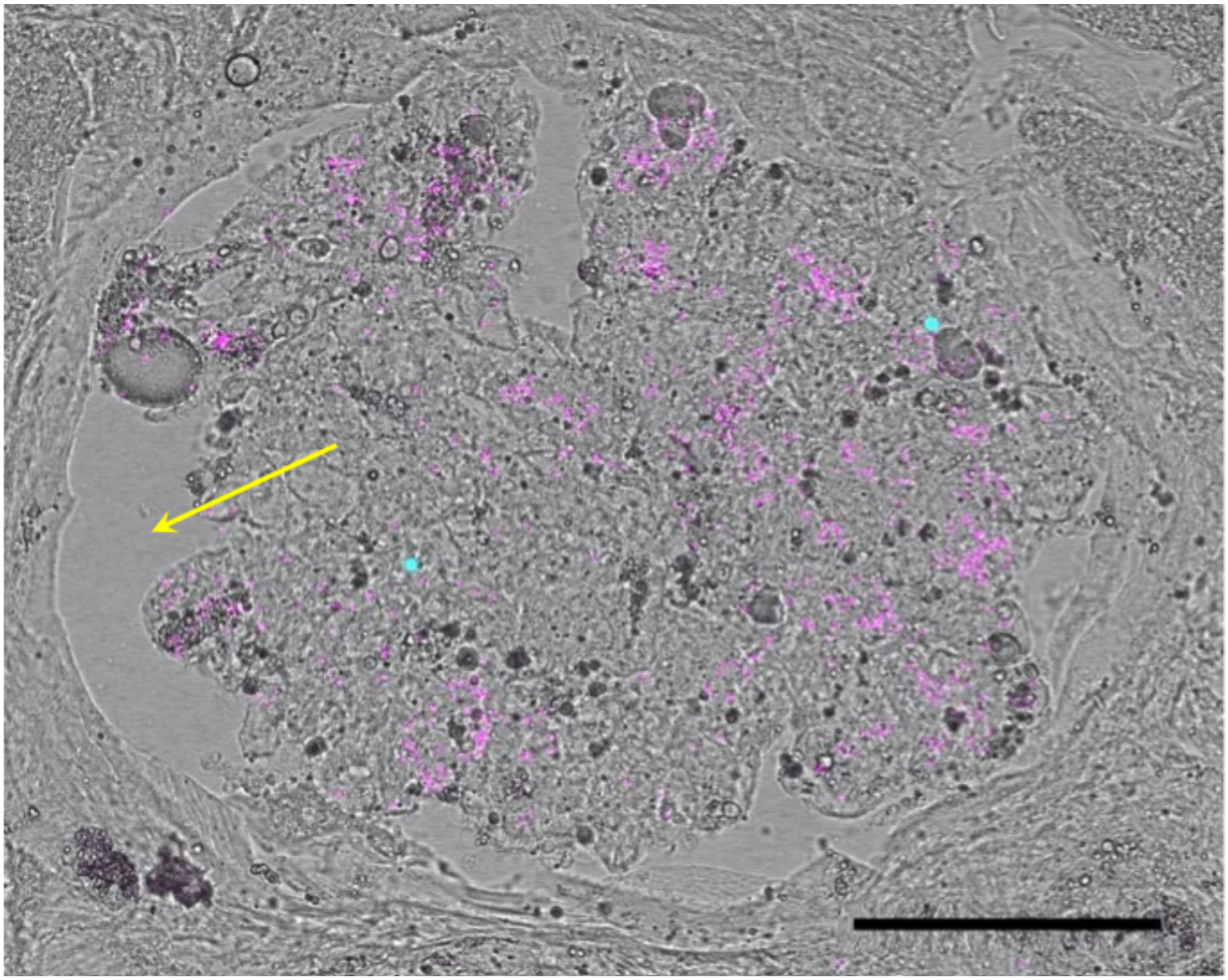

**Supplementary Figure S4. Confocal z-series imaging demonstrates intraglomerular retention of 0.5-µm and 3-µm PS particles.** Representative merged transmitted-light and fluorescence image from a confocal z-series acquired through an 8-µm-thick cryosection. Particle-associated fluorescence (magenta, 0.5-µm PS particles; cyan, 3-µm PS particles) is localized within the glomerular tuft, with no detectable signal in Bowman’s space (yellow arrow). No particle-associated fluorescence was detected in Bowman’s space across more than 30 glomeruli examined by confocal z-series imaging. Scale bar, 100 µm.

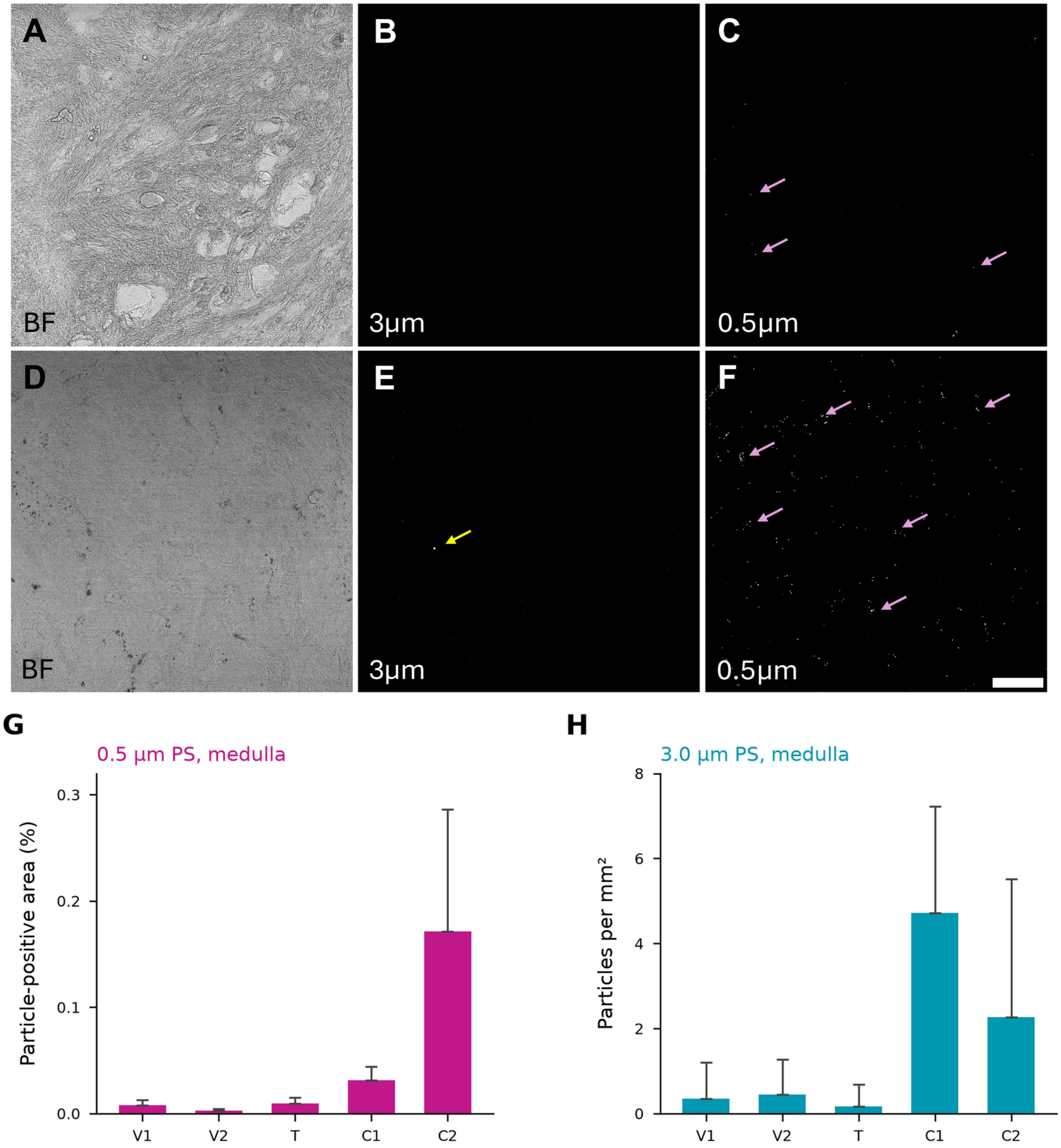



**Supplementary Figure S5. Increased medullary accumulation of polystyrene microplastics in compromised human kidneys.** (A-F) Representative brightfield (BF) and fluorescence images showing the medullary distribution of fluorescent PS microplastics in stable viable (A-C) and compromised (D-F) human kidneys. Panels A and D show corresponding brightfield images; panels B and E show fluorescence from 3.0-µm PS particles, and panels C and F show fluorescence from 0.5-µm PS particles. Yellow and pink arrows indicate representative 3.0-µm particles and 0.5-µm PS particle signals, respectively. (G) Quantification of 0.5-µm PS particle-positive area fraction (%) in medullary tissue across stable viable (V1, V2), transitional (T), and compromised (C1, C2) kidneys. (H) Quantification of 3.0-µm PS particle density (particles/$mm^2$) in medullary tissue across the same kidneys. Bars show the kidney-level value; error bars show the SD across imaging fields (upper half shown). Both particle sizes exhibited greater medullary accumulation in compromised kidneys, consistent with reduced cortical confinement. Scale bar: 100 µm.
